# LORIS: learning from non-coding RNA reduces reading frame bias and improves splice-variant prediction

**DOI:** 10.64898/2026.12.14.773968

**Authors:** Ken Chen, Chuan He, Jian Zhou, Mengjie Chen

## Abstract

In protein-coding genes, codon usage creates a three-nucleotide periodicity in coding regions that is largely absent in introns. Many sequence-based splicing predictors are sensitive to this pattern, causing reading frame bias that impairs variant-effect prediction. To mitigate this, we propose LORIS, a strategy that fine-tunes models on long non-coding RNAs, which are also spliced but subject to weaker coding constraints. LORIS reduced bias across different models and improved variant-effect prediction in 22 of 25 model–benchmark comparisons.

## Main

Deep learning models developed to predict RNA splicing from sequence are widely used to assess the functional effects of genetic variants^1–6^. Although these models achieve strong predictive performance, they may learn sequence features that correlate with splicing but do not directly contribute to its regulation. When variants alter such features without affecting splicing, their effects may be mispredicted^7^. Many splicing predictors, trained predominantly on protein-coding genes, may exploit coding-associated sequence patterns alongside genuine splicing signals, as demonstrated by a recent study showing that splicing predictors use stop-codon depletion and CpG content as predictive features^8^. Protein-coding regions are also strongly shaped by the sequence grammar of codons, with distinct nucleotide compositions across the three codon positions giving rise to a characteristic 3-nt periodicity that is pronounced in coding exons but weak in flanking introns. This pattern may provide an indirect cue for splice-site prediction without necessarily reflecting splicing regulation. Here, we show that splicing predictors commonly exploit 3-nt periodicity as a predictive feature, leading to reading frame-associated bias that can compromise variant-effect prediction. To address this limitation, we leverage long non-coding RNAs (lncRNAs), which undergo splicing but exhibit weaker periodicity. Specifically, we introduce LORIS (LncRNA-Optimized, Reading frame-Insensitive Splicing prediction), a strategy that fine-tunes existing splicing predictors on lncRNA splice-site data to reduce their reliance on reading frame-associated patterns. LORIS reduced reading frame bias in all five models tested and improved variant-effect prediction in 22 of 25 model–benchmark comparisons.

To investigate potential biases in existing splicing models, we evaluated six predictors (SpliceAI^1^, SpliceAI2^6^, Pangolin^3^, AlphaGenome^9^, SpliceBERT^4^ and SpliceTransformer^5^) on OpenSplice^10^, a saturation mutagenesis dataset covering single-nucleotide variants (SNVs) and short deletions across exons in protein-coding messenger RNA genes. We focused initially on SpliceAI^1^, the best-performing model reported in the OpenSplice study, as a representative example. We compared the experimentally measured and SpliceAI-predicted splicing effects of single-nucleotide (1-nt) and three-nucleotide (3-nt) deletions in exons, which shift and preserve the downstream reading frame, respectively. Experimentally, 3-nt deletions showed larger measured effects, whereas SpliceAI predicted larger effects for 1-nt deletions (Fig. 1a). To quantify this discrepancy, we calculated the ratio of mean absolute splicing effects between 1-nt and 3-nt deletions (deletion-effect ratio, *R*_del_), which was 0.85 for experimental measurements but 1.29 for SpliceAI predictions. This contrasting pattern persisted after excluding deletions that introduce stop codons (Extended Data Fig. 1). In contrast, for intronic deletions, which do not directly alter the reading frame, SpliceAI reproduced the measured trend in experiments, with measured and predicted *R*_del_ values of 0.80 and 0.78, respectively (Fig. 1a). This discrepancy was not unique to SpliceAI. On the log₂ scale, all six models had exonic deletion-effect ratios above the experimental reference of −0.24 (Fig. 1b). Five had positive log₂ ratios, indicating larger predicted effects for 1-nt than for 3-nt deletions. Only AlphaGenome had a negative log₂ ratio (−0.14). In contrast, none of the six models showed this preference for intronic deletions (Extended Data Fig. 1).

**Fig. 1.**
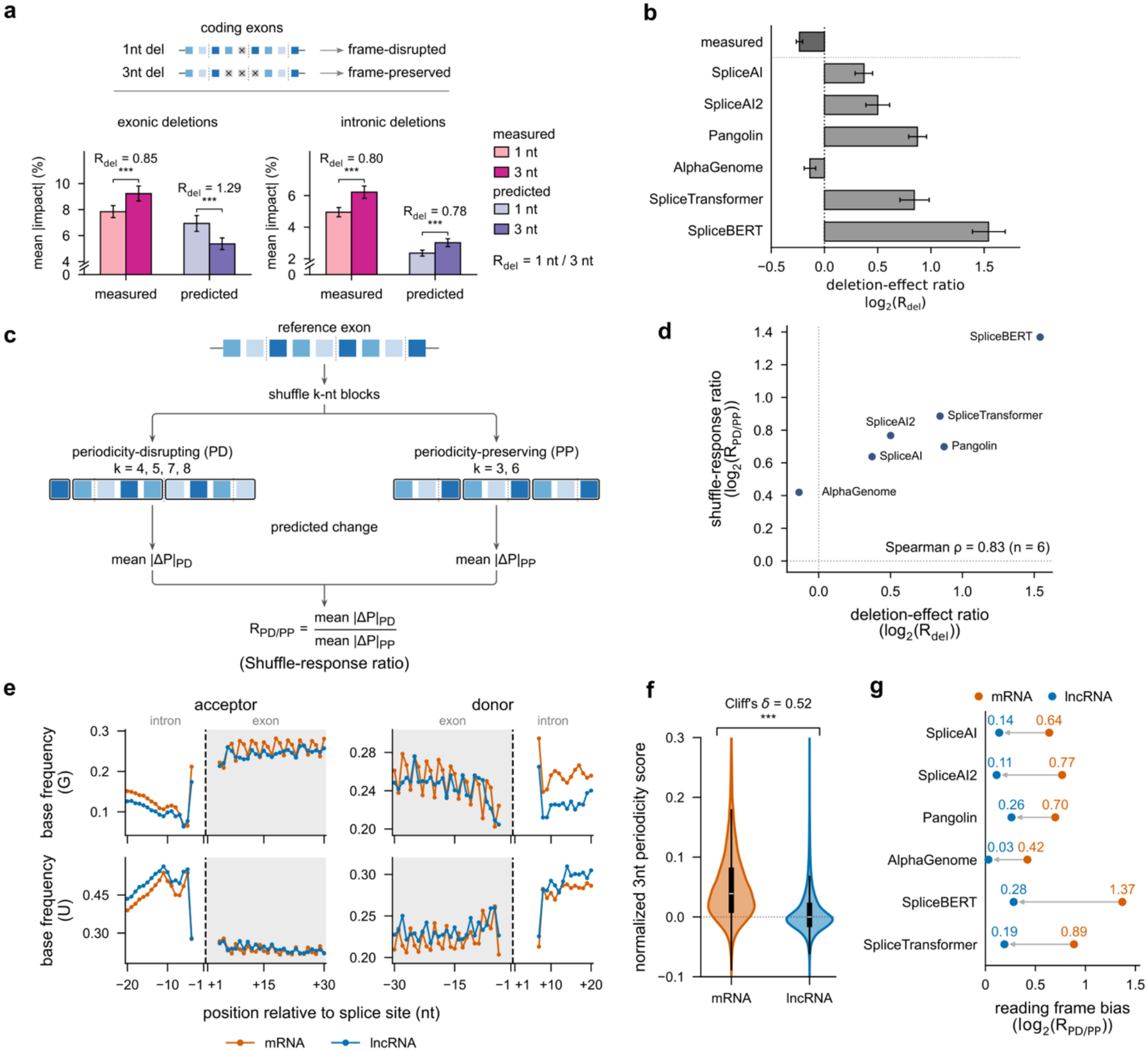
Reading frame responses of splicing predictors. **a**, Mean absolute measured and SpliceAI-predicted effects of 1-nt and 3-nt OpenSplice deletions in exonic and intronic regions. Measured effects indicate absolute change in exon inclusion, expressed in percentage points. Predicted effects are the absolute change in the mean of donor and acceptor probabilities, multiplied by 100. **b**, Exonic deletion-effect ratios for the experimental measurements and six predictors, shown on the log₂ scale. Zero indicates equal mean absolute effects for 1-nt and 3-nt deletions. **c**, Block-shuffling assay used to calculate the shuffle-response ratio (*R*_PD/PP_). *R*_PD/PP_ compares mean |ΔP| under periodicity-disrupting (k = 4, 5, 7, 8) versus periodicity-preserving (k = 3, 6) shuffles. **d**, Association between log_2_(*R_del_*) and log_2_(*R*_PD/PP_). **e**, Guanine and uracil frequencies around coding mRNA and lncRNA splice sites. **f**, Normalized 3-nt periodicity scores in length-matched mRNA and lncRNA exons (n = 31,483 per group), after subtracting the composition-preserving permutation expectation. **g,** log_2_*R*_PD/PP_ in coding and lncRNA exons. Error bars in **a**,**b**, 95% bootstrap CIs. Boxes in **f**, medians and IQRs; whiskers, 1.5× IQR. ***P < 0.001, two-sided Mann–Whitney U tests (**a**,**f**).

This exon-specific discrepancy suggests that these models may indeed exploit reading frame patterns as a feature for splice-site localization. To test for reading-frame bias more directly, we performed a block-shuffle analysis by randomly permuting consecutive nucleotide blocks of 1–9 nt within exons (Fig. 1c; Methods). This approach preserves exon length, overall nucleotide composition and local sequence patterns within each block, while disrupting the original 3-nt periodicity when the block size is not a multiple of three (Extended Data Fig. 2a). For coding exons, additional constraints were applied to prevent the introduction of in-frame stop codons. We compared changes in predicted splice-site probabilities across the nine block sizes. In coding exons, all six models showed smaller prediction changes at block sizes of 3 and 6 nt than at neighboring block sizes (Extended Data Fig. 2b–g), indicating a preference for patterns that preserve the 3-nt phase. To quantify this preference, we compared periodicity-preserving (PP) shuffles (3 and 6 nt) with periodicity-disrupting (PD) shuffles (4, 5, 7 and 8 nt; Methods). We defined the shuffle-response ratio (*R*_PD/PP_) as the mean absolute change in predicted splice-site probability under PD shuffles divided by that under PP shuffles. On average, PD shuffles used larger blocks than PP shuffles (6 versus 4.5 nt) and thus preserved more local sequence context. Any additional motif disruption from the shorter PP blocks would tend to increase the denominator and lower *R*_PD/PP_, making the comparison conservative. Across the six models, the shuffle-response ratio was consistent with the exonic deletion-effect ratio (Spearman’s ρ = 0.83, Fig. 1d), making sensitivity to reading frame a plausible explanation for the observed deletion-length bias.

The sensitivity of splicing models to these patterns likely stems from the sequence architecture of protein-coding genes, where splice junctions are nonuniformly distributed relative to codon boundaries^11^ (Extended Data Fig. 3a). Consistent with this nonuniform distribution, when aligning sequences at annotated splice sites we observed pronounced 3-nt periodicity in nucleotide frequencies within coding exons, but not in flanking introns. The two strongest patterns are shown in Fig. 1e, with profiles for all four nucleotides in Extended Data Fig. 3b–d. Because 1-nt exonic deletions shift the phase of this 3-nt periodicity both within the exon and relative to splice sites, whereas 3-nt deletions preserve it, this periodicity provides an indirect cue that models exploit, contributing to the observed bias. However, this periodicity was substantially weaker in lncRNA exons than in coding exons (two-sided Mann–Whitney U test P<10^-16^; Cliff’s δ = 0.52; Fig. 1f). Using the shuffle-response ratio as a measure of reading frame bias, we found that all six models showed greater bias in coding exons than in lncRNA exons (Fig. 1g). Excessive sensitivity to exonic 3-nt periodicity may compromise variant-effect prediction when mutations disrupt this periodicity without proportionate effects on splicing.

Given that lncRNAs undergo splicing but exhibit weaker exonic 3-nt periodicity, we investigated whether they could help reduce reading frame-associated bias by fine-tuning five splicing models on lncRNA sequences (Fig. 2a; Methods). Fine-tuned models are denoted by the suffix “-LORIS”. SpliceAI2 was excluded from all fine-tuning-related analyses due to licensing restrictions. We first examined whether lncRNA fine-tuning preserved splice-site recognition in protein-coding genes. Using SpliceAI as a representative model, we found that fine-tuning increased donor and acceptor average precision (AP) on lncRNAs by 14.1% and 16.4%, respectively, while causing only modest decreases of 1.3% and 2.5% on messenger RNAs (mRNAs) (Extended Data Fig. 4). SpliceAI-LORIS reduced the predicted 1-nt/3-nt deletion-effect ratio (*R*_del_) from 1.29 to 0.87, closely matching the experimentally measured ratio of 0.85 (Fig. 2b). Similarly, shuffle-based reading frame bias (log_2_(*R*_PD/PP_)) decreased from 0.64 to 0.09 (Fig. 2b and Extended Data Fig. 5). Reductions in both measures were also observed across the other four models, although the magnitudes varied. Fine-tuning on lncRNA data thus appears to reduce model sensitivity to reading frame-associated periodicity, bringing predicted deletion-length effects closer to experimental observations.

**Fig. 2.**
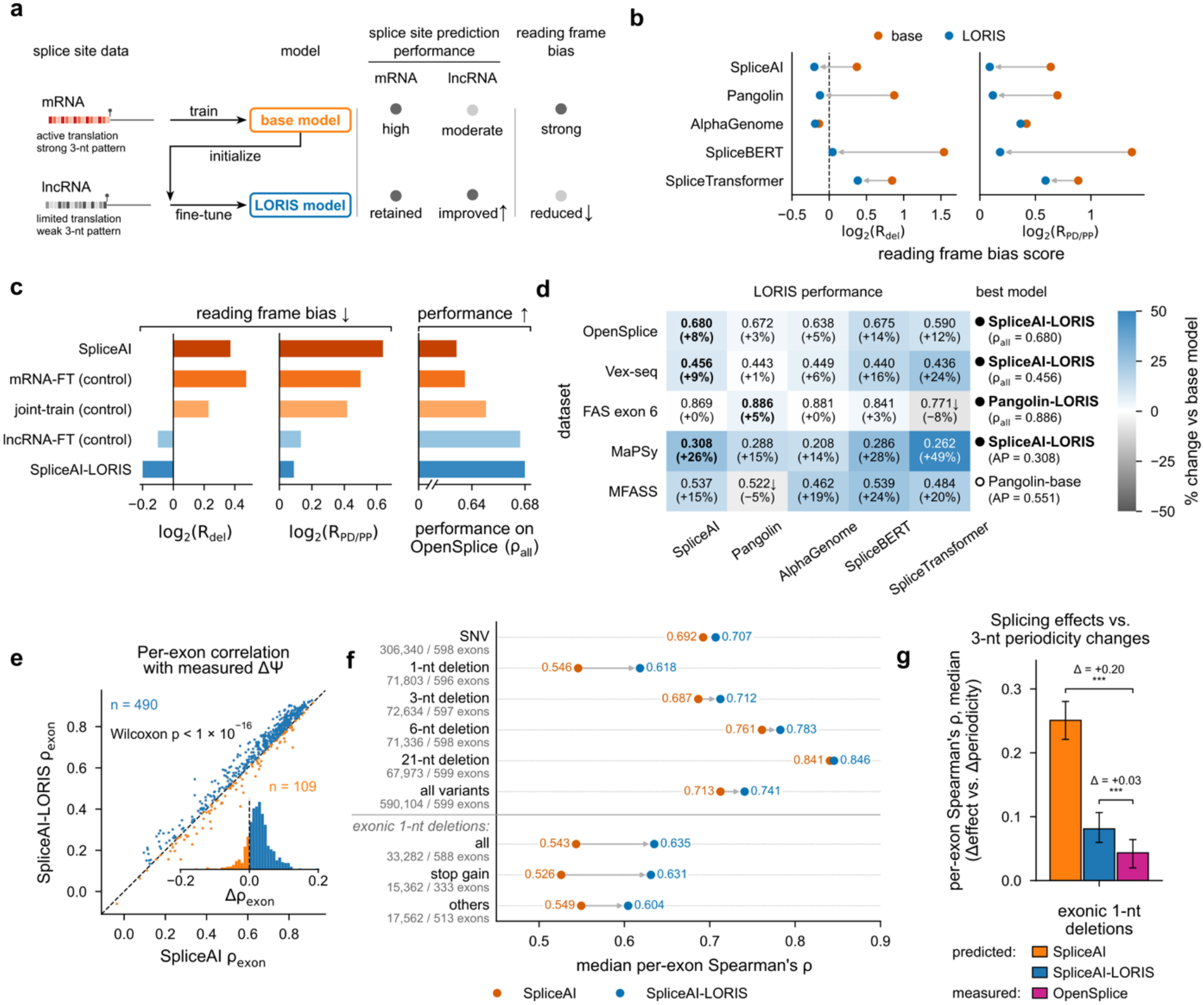
lncRNA fine-tuning and variant-effect prediction. **a**, Overview of LORIS. **b**, Deletion-based (left) and shuffle-based (right) bias scores for base and LORIS models. **c**, Bias and OpenSplice performance for SpliceAI, three control training strategies, and SpliceAI-LORIS. **d**, LORIS performance across five benchmarks: Spearman’s ρ (OpenSplice, Vex-seq, FAS) or average precision (MaPSy, MFASS). Downward arrows mark decreases. **e**, Per-exon correlations with measured ΔΨ for SpliceAI and SpliceAI-LORIS (n = 599 exons). P < 10⁻¹⁶, two-sided paired Wilcoxon test. **f**, Median per-exon ρ by variant group. **g**, Per-exon Spearman’s correlations between changes in 3-nt periodicity and measured or predicted splicing effects of exonic 1-nt deletions (*n* = 533 exons). Bars show medians with 95% exon-bootstrap confidence intervals. Δ denotes the median per-exon difference in ρ (predicted − measured). \*\*\**P* < 0.001, two-sided paired Wilcoxon signed-rank tests. Analyses in **e**–**g** require ≥5 variants per exon.

To assess whether the benefits of LORIS arose from lncRNA supervision rather than simply from additional fine-tuning, we subjected SpliceAI to mRNA fine-tuning using mRNA genes excluded from the original SpliceAI training. As a representative control, we constructed a matched lncRNA fine-tuning dataset from the same chromosomes with a similar number of training windows (Methods). Compared with mRNA fine-tuning, lncRNA fine-tuning reduced both *R*_del_ (0.93 versus 1.39) and log_2_*R*_PD/PP_ (0.13 versus 0.50), while improving OpenSplice correlation (*ρ*_all_ = 0.676 versus 0.635). These results approached those of SpliceAI-LORIS (0.87, 0.09 and 0.680, respectively; Fig. 2c). The lncRNA control also outperformed mRNA fine-tuning across all five experimental benchmarks (Supplementary Table 1). We also trained a model from scratch on combined mRNA and lncRNA data to see if this approach could reproduce the advantages of LORIS; however, this model retained greater reading frame bias (*R*_del_ = 1.17; log_2_*R*_PD/PP_ = 0.42) and lower OpenSplice correlation (*ρ*_all_ = 0.651) than either lncRNA fine-tuning approach (Fig. 2c). Joint training also performed worse on four of the five benchmarks, with FAS exon 6 being the exception (Supplementary Table 1). We concluded that the benefits of LORIS cannot be explained by additional fine-tuning alone, and that lncRNA-specific fine-tuning is more effective than joint mRNA–lncRNA training at reducing reading frame-associated bias and improving variant-effect prediction.

Following these SpliceAI control comparisons, we examined whether the benefits of LORIS generalized across different splicing models and experimental benchmarks. We evaluated LORIS-corrected models on five benchmarks (OpenSplice, Vex-seq, FAS exon 6, MaPSy and MFASS), observing improvements in 22 of 25 model–benchmark comparisons (Fig. 2d; Extended Data Figs. 6 and 7). Performance remained essentially unchanged for SpliceAI on FAS exon 6, while decreases were observed only for Pangolin on MFASS (−5.2%) and SpliceTransformer on FAS exon 6 (−7.6%; Supplementary Table 2). Among the base and LORIS versions of the five models, SpliceAI-LORIS achieved the highest performance on OpenSplice, Vex-seq and MaPSy (Fig. 2d). Median per-exon correlations between predicted and measured results increased for all five models across every tested exonic SNV class and deletion length (Extended Data Fig. 8a); splice-site and intronic regions were the only places where shifts in performance varied by model and variant class (Extended Data Fig. 8b,c).

Focusing on SpliceAI-LORIS, we further examined its performance gains across individual exons and variant classes in OpenSplice. With all SNVs and deletion lengths pooled within each exon, SpliceAI-LORIS achieved higher per-exon Spearman’s *ρ* than SpliceAI in 490 of 599 exons (two-sided paired Wilcoxon signed-rank test, *P* < 10^−16^; Fig. 2e). Improvements were observed for SNVs and all four deletion lengths, with the largest gain for 1-nt deletions (median per-exon *ρ*, Δ*ρ* = +0.072), compared with smaller gains for 3-nt (+0.026), 6-nt (+0.021) and 21-nt deletions (+0.005; Fig. 2f and Supplementary Table 3). Within exonic regions, the improvement for 1-nt deletions was more pronounced (0.543 to 0.635; Δ*ρ* = +0.092). While this gain was larger for exonic 1-nt deletions associated with stop-codon gains (0.526 to 0.631), other 1-nt deletions still showed an increase (0.549 to 0.604; Fig. 2f). Together, these results show that the benefits of LORIS extend beyond stop-codon-associated variants, with particularly pronounced improvements for frame-disrupting 1-nt deletions.

To assess whether LORIS reduced model reliance on 3-nt periodicity, we compared the relationships between periodicity changes and the measured or predicted splicing effects of exonic 1-nt deletions. Specifically, in each exon, we calculated Spearman’s correlations between deletion-induced changes in normalized 3-nt periodicity scores and either experimentally measured or model-predicted splicing effects, using the measured correlation as a reference for excess model dependence on periodicity. SpliceAI predictions showed substantially stronger correlations with periodicity changes than the measurements, whereas SpliceAI-LORIS showed weaker correlations that more closely matched the experimental reference. The median per-exon difference between predicted and measured correlations decreased from +0.20 for SpliceAI to +0.03 for SpliceAI-LORIS (Fig. 2g). Together with the improvements in variant-effect prediction described above, this narrowing of the gap in correlation between model and experimental scores provides further evidence that LORIS reduces model reliance on reading frame-associated periodicity.

Finally, we evaluated SpliceAI-LORIS on naturally occurring rare variants using matched RNA-seq and genotype data from 427 lymphoblastoid cell lines. Compared with SpliceAI, SpliceAI-LORIS improved average precision (AP) for identifying variants associated with splice-site loss by 6.4% (0.246 versus 0.231), whereas AP for splice-site gains did not differ significantly (0.173 versus 0.176; *P* **=** 0.42; Extended Data Fig. 9a). As an example, a rare missense variant at the last nucleotide of an *MX1* exon (c.1432G>A; p.D478N) alters the donor-site sequence and was associated with increased exon skipping: the pooled skipping-junction fraction was 55.3% in two carriers versus 6.7% in 425 non-carriers (Extended Data Fig. 9b). SpliceAI-LORIS predicted a donor-probability decrease from 0.813 to 0.621, compared with 0.998 to 0.991 for SpliceAI. Relative to each model’s predictions for non-disrupting variants, the predicted donor loss ranked in the top 0.68% for SpliceAI-LORIS versus the top 15% for SpliceAI. Additional examples likewise showed stronger prioritization of splice-disrupting variants by SpliceAI-LORIS (Extended Data Fig. 9c–e). These examples illustrate how reducing reading frame bias improves sensitivity to local splice-site disruptions that base models underestimate.

Taken together, our findings show that reliance on reading frame-associated sequence patterns is a widespread source of bias in splicing predictors and that lncRNA fine-tuning can reduce this bias to improve variant-effect prediction across diverse models. The broad improvements across exonic variant classes (Extended Data Fig. 8a), together with the closer agreement between predicted and measured associations with changes in 3-nt periodicity (Fig. 2g), support a contribution of this bias to prediction errors. However, because performance gains did not consistently scale with reductions in reading frame bias across models, additional factors may also contribute to the improvements in variant-effect prediction.

This bias reflects a general challenge for sequence-based models. Reading frame-associated patterns can help identify splice sites in protein-coding genes, but they are not necessarily determinants of splicing. Because these patterns accompany splice sites consistently across loci, models trained on sequence alone cannot readily distinguish them from genuine splicing signals. As a result, such models may misjudge the relative impact of frame-disrupting and frame-preserving variants. LORIS provides a practical strategy for reducing reading frame bias across different model architectures through fine-tuning. Moreover, block-shuffle analysis offers an in silico framework for assessing model dependence on reading frame-associated patterns without requiring experimental variant-effect measurements, while preserving exon length and overall nucleotide composition.

Despite substantial improvements across experimental benchmarks, LORIS improved rare-variant splice-site loss prediction but not gain prediction. Further improvements may require combining lncRNA fine-tuning with more informative prediction objectives, such as splice-site usage and splice-junction prediction. In addition, residual reading frame bias in some LORIS-corrected models and the dependence on high-quality non-coding annotations motivate the exploration of complementary training strategies. These limitations notwithstanding, LORIS represents a simple and effective method to correct for a widespread source of bias in sequence-to-splicing models. More broadly, our findings highlight the importance of distinguishing protein-coding constraints from splicing-regulatory signals for reliable variant-effect prediction.

## Methods

### Datasets

We used the OpenSplice dataset as the primary benchmark because of its large scale and saturation mutagenesis design, which provides extensive variant coverage across the exons and flanking intronic regions. It comprises 590,104 variants across 599 human exons, including 306,343 single-nucleotide variants (SNVs) and 283,761 deletions of 1, 3, 6 or 21 nucleotides (nt)^10^. Variant effects are represented as the changes in exon percent spliced in (ΔΨ). The large sample size of OpenSplice enables per-exon evaluation and stratification by genomic region and variant type to account for differences among exons and variant types (Supplementary Fig. 1). Given that variants near splice sites tend to have a larger impact on splicing^12^, we classified variants into exonic, intronic or splice-site groups to reduce confounding by distance. Splice-site regions were defined as 20 intronic and 3 exonic nucleotides at acceptors and 3 exonic and 6 intronic nucleotides at donors^13^. Any variant overlapping these regions was assigned to the splice-site group, and the remaining variants were classified as exonic or intronic according to their genomic location.

Additional benchmarks include Vex-seq^12^, the FAS exon 6 mutagenesis screen^14^, MFASS^15^ and MaPSy^16^. Vex-seq contains 2,055 variants, and FAS includes 7,918 substitutions, insertions and deletions. MFASS comprises 27,733 SNVs, including 1,050 splice-disrupting variants with measured ΔΨ ≤ −50 percentage points. MaPSy analyses used the CAGI5 set of 4,951 exonic SNVs, including 440 exonic splicing mutations with concordant effects in vitro and in vivo.

### Model evaluation

We evaluated the variant-effect prediction performance of SpliceAI, Pangolin, SpliceBERT, SpliceTransformer, AlphaGenome and their LORIS counterparts across multiple datasets. Base-model predictions were generated using published pretrained weights. Base and fine-tuned models were evaluated on the same variant sets using a common dataset-specific variant-score definition within each model pair (see “Variant-impact prediction”). For models with ensembles (SpliceAI, SpliceAI2, Pangolin and SpliceBERT), variant-effect scores were averaged across the members. We selected SpliceAI as the representative model for detailed analyses because it was trained exclusively on protein-coding genes, allowing a clearer assessment of the contribution of lncRNA fine-tuning, and achieved the best performance in the original OpenSplice benchmark.

For OpenSplice, Vex-seq and FAS, overall performance was assessed using Spearman’s rank correlation between predicted scores and experimental splicing measurements, based on all variants within each dataset (*ρ*_all_). Classification performance on MFASS and MaPSy was assessed using average precision (AP), an estimate of the area under the precision–recall curve. Model performance on OpenSplice was additionally evaluated for SNVs and each deletion length (1-, 3-, 6- and 21-nt), respectively, stratified by exonic, splice-site and intronic regions. Exonic SNVs were further grouped by functional variant type as synonymous, missense or stop-codon variants. Within each group, Spearman correlations were calculated for each exon with at least five variants available in the group, and the median across eligible exons was reported as *ρ*.

### Reading frame bias analysis

We first compared the predicted splicing effects of 1-nt and 3-nt deletions in OpenSplice across all six models. Predicted deletion effects were scored as Δ*P* = Δ*P*_donor_ + Δ*P*_acceptor_, where each Δ*P* is the alternate-minus-reference change in splice-site probability. The deletion-based bias score was defined as

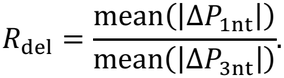

Values above 1 indicate larger mean absolute effects for 1-nt than for 3-nt deletions. The same ratio was calculated from absolute measured ΔΨ values in OpenSplice, providing an experimental reference. In coding exons, 1-nt deletions shift the downstream reading frame, whereas 3-nt deletions preserve it. Excess sensitivity to 1-nt deletions relative to the experimental reference can therefore reflect reading frame-associated bias. Ratios were calculated separately for exon bodies and introns, as intronic deletions do not directly alter the coding reading frame.

Deletions can change sequence length and alter nucleotide positions relative to codon boundaries. We therefore designed a block-shuffle test that preserved exon length and nucleotide composition while randomly reordering consecutive *k*-nt blocks (*k* = 1–9). The three nucleotides at each exon end were kept fixed to retain core splice site sequences. Block sizes divisible by three (*k* = 3,6,9) preserve codon-position composition and were classified as periodicity-preserving (PP); other block sizes were classified as periodicity-disrupting (PD). Coding-exon shuffles were constrained to avoid introducing in-frame stop codons, minimizing potential confounding effects of stop-codon introduction on model predictions. Analogous to *R*_del_, we quantified the shuffle-based bias score as

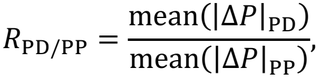

where Δ*P* is the shuffled-minus-reference change in predicted donor or acceptor probability. Responses were first averaged across replicate shuffles and then pooled with equal weight for each exon, splice-site type and block size. Reading frame bias was reported as log_2_(*R*_PD/PP_). Zero indicates equal mean responses to PD and PP shuffles, and higher values indicate greater sensitivity to PD shuffles. Scores were calculated separately for coding mRNA and lncRNA exons in all six models.

For the main analyses, we sampled mRNA exons of 100–4,999 nt from protein-coding genes, retaining only exons within coding sequences. To obtain a more uniform length distribution, we sampled up to 20 exons from each 100-nt bin. LncRNA exons were similarly sampled across the same length range using a length-stratified strategy, yielding 591 mRNA and 571 lncRNA exons. We used 4-, 5-, 7- and 8-nt blocks for PD shuffles and 3- and 6-nt blocks for PP shuffles. Here, 1- and 2-nt shuffles were excluded to limit disruption of local sequence order and 9-nt blocks because they preserve longer local sequence and are therefore expected to have smaller effects on predictions. Model rankings remained similar across the tested block-size combinations, and mRNA scores exceeded lncRNA control scores for all six models under every combination (Supplementary Fig. 2). Protecting longer terminal sequences reduced the overall magnitude of shuffling effects, but the difference between PD and PP shuffles persisted, with higher bias scores in coding than in lncRNA exons across all settings (Supplementary Fig. 3).

### Nucleotide composition and 3-nt periodicity

We examined nucleotide composition around mRNA and lncRNA splice sites by aligning genomic sequences at annotated donor and acceptor sites in the direction of transcription. Nucleotide frequencies were calculated at each position within 30 nt upstream and downstream of the splice sites.

To quantify exonic 3-nt periodicity, we partitioned positions in complete exon sequences into three groups according to their offsets modulo three from the exon’s 5′ end. Each group contained every third nucleotide, with group sizes differing by at most one. The raw periodicity score measured differences in nucleotide composition among these groups but decreased with exon length (Spearman’s *ρ* = −0.29 for mRNA and −0.54 for lncRNA). To correct for this length-dependent background, we subtracted the expected raw score under random permutations preserving sequence length and nucleotide composition:

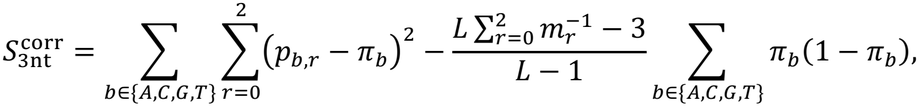

where *L* is the exon length, *m_r_* is the number of positions in group *r*, *p_b_*_,*r*_ is the frequency of nucleotide *b* in group *r*, and 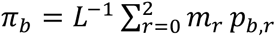 is its frequency across the full exon. The first term is the raw score, and the second is its exact expectation under this permutation background. The normalized score therefore has an expected value of zero under the background, with larger positive values indicating stronger 3-nt periodicity beyond chance. After normalization, correlations with exon length were weak (*ρ* = 0.07 for both biotypes; Supplementary Fig. 4a,b). This score requires no reading frame annotation and can be applied to both coding and non-coding sequences.

For the mRNA–lncRNA comparison, we selected nonredundant internal exons of at least 36 nt from canonical GENCODE v50lift37 transcripts on GRCh37, retaining only fully coding mRNA exons. Complete exon sequences were analyzed in the direction of transcription. Sequences containing ambiguous nucleotides were excluded. To control for differences in exon length between biotypes, we sampled equal numbers of mRNA and lncRNA exons without replacement within each 10-nt length bin. This yielded 31,483 exons per biotype with closely matched length distributions (two-sided Kolmogorov–Smirnov test, *P* = 0.75; Supplementary Fig. 4c). Normalized scores were compared between biotypes using a two-sided Mann–Whitney U test.

For Fig. 2g, we calculated normalized periodicity scores for the complete reference and alternate exon sequences, respectively, using the corresponding sequence length, group sizes and nucleotide composition. Deletion-induced changes were defined as 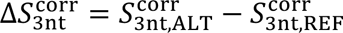 Within each exon, we calculated Spearman’s correlations between these changes and measured ΔΨ or signed variant-effect scores from SpliceAI and SpliceAI-LORIS. Only exons with at least five exonic 1-nt deletions and defined correlations for all three sources were included.

### Variant-impact prediction

We scored variant effects on exon inclusion as the sum of changes in predicted donor and acceptor probabilities:

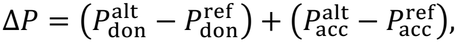

where each *P* is the predicted probability at the exact annotated splice-site position in the reference or alternate sequence. Alternate-sequence coordinates were adjusted for indels, and sites removed by a deletion were assigned *P*^alt^ = 0. Scores were averaged across ensemble members. We used Δ*P* directly to calculate Spearman correlations with experimentally measured exon ΔPSI for OpenSplice and Vex-seq, and with PSI for FAS. For classification, scores were transformed according to each dataset’s definition of splice-altering variants: |Δ*P*| for MaPSy, which includes both increased and decreased splicing, and −Δ*P* for MFASS, which defines disruption by reduced exon inclusion.

Because predicted splice-site probabilities are bounded between 0 and 1, probability-based scores may underestimate variant effects at sites with high predicted probabilities due to saturation. To assess this effect, we also evaluated logit-based scores (Δ*L*), where logit(*P*) = ln[*P*/(1 − *P*)]. Probabilities were clipped to [*ε*, 1 − *ε*], with *ε* = 10^−4^, before transformation. For ensembles, reference and alternate probabilities were first averaged across members at each site. Logit-based scoring improved base-model performance in 23 of 25 model–benchmark comparisons, and LORIS fine-tuning still improved performance in 22 of 25 comparisons on this scale, although gains were generally smaller (Supplementary Tables 4 and 5). For consistency with the previous studies^3,6^, probability-based scores (ΔP) were retained for the main results.

SpliceAI2 was evaluated as a pretrained comparator using its official command-line interface for OpenSplice, Vex-seq, MFASS and MaPSy. Scores averaged gain-minus-loss deltas at native sites, represented by the adjacent intronic bases, using the top ten reported outputs rounded to 0.01.

### Fine-tuning splicing models

We fine-tuned pretrained splicing models on lncRNA splice-site data to reduce reading frame-associated bias. Datasets were constructed from multi-exon lncRNA transcripts in GENCODE v50 (GRCh38) and v50lift37 (GRCh37), using GRCh37 for SpliceAI, Pangolin and SpliceBERT and GRCh38 for AlphaGenome and SpliceTransformer. Chromosomes 1, 3, 5, 7 and 9 were held out from fine-tuning, with paralog-flagged genes excluded from evaluation. From the remaining chromosomes, 1,000 genes were randomly selected for validation in each dataset, with the rest used for training. Donors and acceptors were labeled at the last and first exonic bases, respectively.

All models were fine-tuned using cross-entropy loss, AdamW^17^ and cosine learning-rate decay. Model-specific fine-tuning strategies, training configurations and checkpoint selection criteria are summarized in Supplementary Table 6.

### Comparison of fine-tuning and training strategies

To compare LORIS with alternative training strategies, we evaluated two additional approaches using SpliceAI: mRNA fine-tuning and joint mRNA–lncRNA training from scratch. To distinguish the effects of lncRNA supervision from those of additional fine-tuning, we constructed matched mRNA and lncRNA fine-tuning datasets. Specifically, we selected GTEx mRNA genes from chromosomes 3, 5, 7 and 9 (GRCh37), which were excluded from the original SpliceAI training, to ensure that the mRNA sequences were previously unseen in the original training data. The use of these chromosomes for fine-tuning was restricted to this matched mRNA–lncRNA comparison. All other experiments retained the original chromosome partition. We constructed a matched lncRNA dataset from the same chromosomes using GENCODE v50lift37 annotations, with identical window lengths and similar numbers of training windows. For each RNA type, 400 genes were randomly selected for validation leaving 3,011 mRNA and 5,639 lncRNA genes for training, corresponding to 47,465 and 46,369 training windows, respectively. Chromosome 1 remained held out for splice-site evaluation. Each of the five pretrained SpliceAI networks was independently fine-tuned on both datasets using the input geometry and optimization settings described above. Checkpoints were selected based on the mean donor and acceptor top-K accuracy on the corresponding validation set.

For joint training, five SpliceAI-10k networks were trained from random initialization on combined GTEx mRNA and GENCODE lncRNA data. This experiment followed the original chromosome partition, with chromosomes 1, 3, 5, 7 and 9 held out for testing and 1,000 genes per RNA type reserved for validation. Training used an initial learning rate of 10⁻³ and otherwise the same optimization settings as fine-tuning. Checkpoints were selected by maximizing the geometric mean of the mRNA and lncRNA validation scores, each defined as the mean donor and acceptor approximate average precision (AP).

All training runs described here lasted at most 20 epochs, with early stopping after five consecutive epochs without improvement in the corresponding validation metric. Variant-effect benchmarks and *R*_del_ calculations used five-network ensemble predictions, whereas block-shuffling analyses used the first network of each ensemble.

### Construction of the rare-variant dataset

We matched total RNA-seq data from ENCODE^18^ with genotypes from the 1000 Genomes Project^19^, retaining 427 lymphoblastoid cell lines (LCLs) after genotype identity checks (Supplementary Data 1). Junction counts were derived from STAR^20^ alignments to personal diploid genomes, whereas splice-site usage was calculated from reference-genome alignments. We considered autosomal SNVs and indels (length change ≤50 bp) carried by one to four individuals within 50 nt of expressed splice-junction ends, pairing each variant with nearby splice sites (variant–site pairs). Following the RNA-seq validation framework of SpliceAI^1^, pairs were classified as splice-site gains, losses or unchanged based on junction evidence from carriers and non-carriers, supplemented by anchor-usage tests adapted from SpliceAI2^6^ and splice-site usage tests for detecting losses associated with intron retention. Calling thresholds were calibrated using pseudo-carriers to match SpliceAI’s reported false-validation rates (1.8% for gains and 5.7% for losses). Evaluation was restricted to ascertainable sites, requiring at least one carrier expressing the gene (>200 unique fragments across annotated junctions) and, among gene-expressing non-carriers, a mean of ≥10 unique fragments for the relevant junction (reference for gains or lost for losses), with ≥10 fragments in at least five individuals. Variants in V(D)J loci and pairs with another co-carried rare variant (≤4 carriers) within 50 nt of the focal variant or site were excluded. The final evaluation sets contained 2,760 gain-labeled and 124,185 unchanged pairs for gain prediction, and 5,723 loss-labeled and 57,817 unchanged pairs for loss prediction. For precision–recall analysis, each variant–site pair was scored as *P*_alt_ − *P*_ref_ for gains and *P*_ref_ − *P*_alt_ for losses, using the predicted probability of the candidate donor or acceptor site. We compared AP using 2,000 paired bootstrap resamples of variant–gene-strand records and applied Holm correction to the two model comparisons within each task.

To compare individual variants across models with different score calibrations, we ranked their predicted effects against model-specific distributions of unchanged variant–site pairs. For splice-site loss, the score was defined as the reference-minus-alternate probability change at the tested site (*P*_ref_ − *P*_alt_). The null rank was the fraction of unchanged pairs of the same splice-site type in the Extended Data Fig. 9a loss-task negative set with scores at least as high as that of the case variant (28,502 acceptor and 29,315 donor pairs). This rank represents the empirical false-positive rate at the case variant’s score threshold. Ranks were displayed as −log_10_(rank), with a minimum rank of 1/n assigned when no null pair had an equally high score. To assess the effects of probability saturation, rankings were also evaluated on the logit scale using *ε* = 10^−3^ and 10^−4^.

## Data availability

Model weights and data generated in this study are available on Zenodo (https://doi.org/10.5281/zenodo.25136445). Previously published datasets and models were obtained from the following sources: SpliceAI training data from Illumina BaseSpace (https://basespace.illumina.com/s/5u6ThOblecrh); OpenSplice data from https://github.com/lehner-lab/OpenSplice; FAS data from https://github.com/lehner-lab/fas-indel-library; MFASS, Vex-seq, and MaPSy data from the MMSplice repository (https://github.com/gagneurlab/MMSplice_paper); and SpliceBERT models fine-tuned for splice-site prediction from https://github.com/chenkenbio/SpliceBERT-analysis. ENCODE RNA-seq data are available at https://www.encodeproject.org/, with dataset and file accessions listed in Supplementary Data 1. 1000 Genomes Project genotype data are available at https://ftp.1000genomes.ebi.ac.uk/vol1/ftp/release/20130502/.

## Code availability

The source code for LORIS is available on GitHub at https://github.com/chenkenbio/loris-splicing, and the scripts used to reproduce the analyses in this manuscript are available at https://github.com/chenkenbio/loris-manuscript.

## Acknowledgements

We thank Frederick Naumann for his comments and edits that improved the manuscript. We acknowledge the Center for Research Informatics and the Research Computing Center at the University of Chicago for providing computational resources. Claude Code (Anthropic) and Codex (OpenAI) assisted with benchmarking and the preparation of scripts for computational analyses.

## Author contributions

K.C., J.Z. and M.C. designed the study and the LORIS framework. K.C. implemented the framework, performed all computational analyses. C.H. provided advice and contributed to scientific discussions. J.Z. and M.C. supervised the research. K.C. and M.C. wrote the manuscript, with revisions by J.Z. All authors reviewed and approved the final manuscript.

---

**Extended Data Fig. 1.**
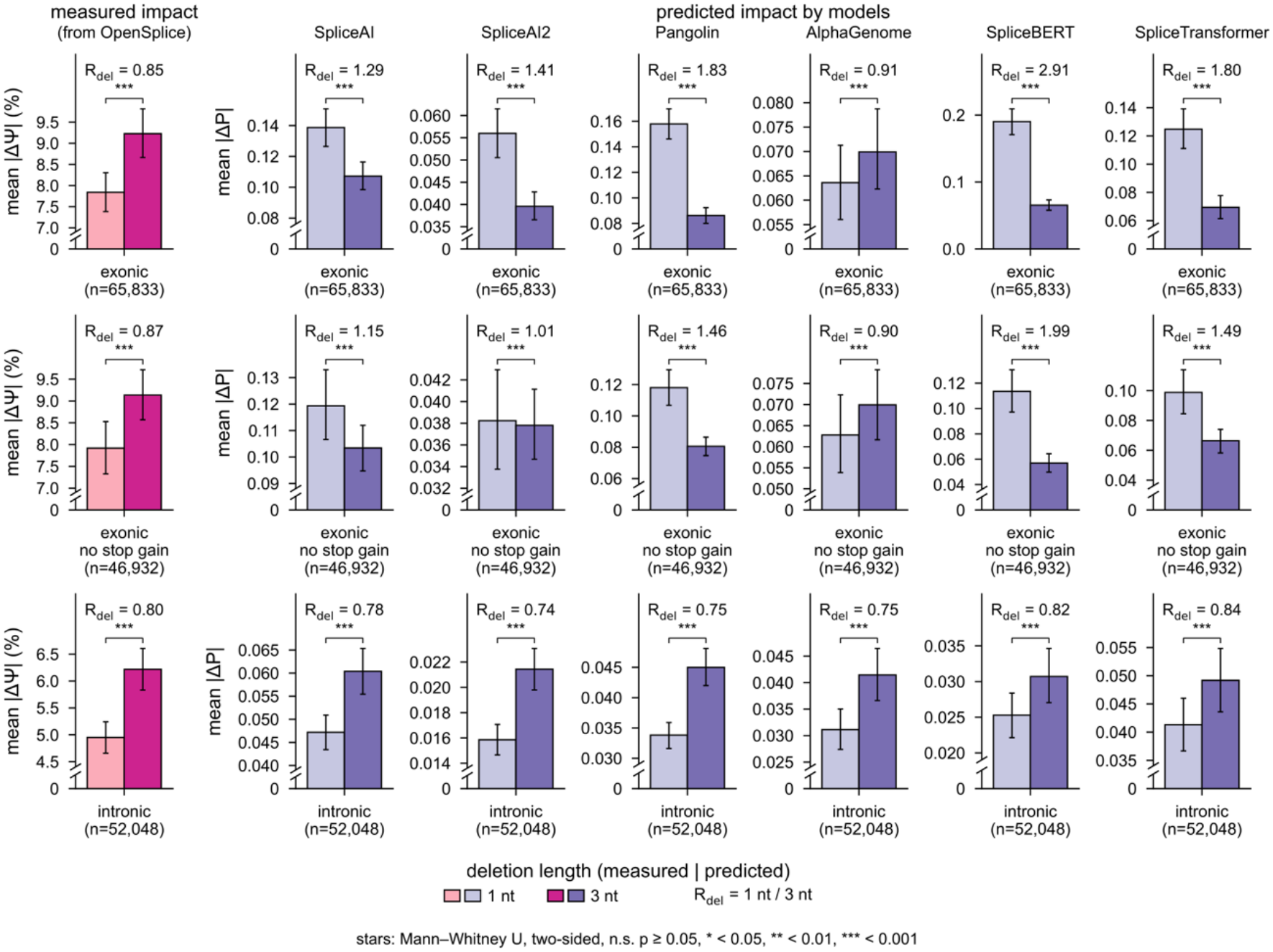
Deletion-length effects across splicing models. Mean absolute measured and predicted effects of 1-nt and 3-nt deletions in all exonic, stop-gain-free exonic and intronic groups (top to bottom; n = 65,833, 46,932 and 52,048 variants, respectively, pooled across deletion lengths). Undetermined stop-gain variants are excluded from the stop-gain-free group. *R*_del_ denotes the 1-nt/3-nt mean absolute effect ratio. Error bars indicate 95% exon-bootstrap confidence intervals. Unadjusted two-sided Mann–Whitney U tests: *P < 0.05, **P < 0.01, ***P < 0.001; n.s., P ≥ 0.05.

**Extended Data Fig. 2.**
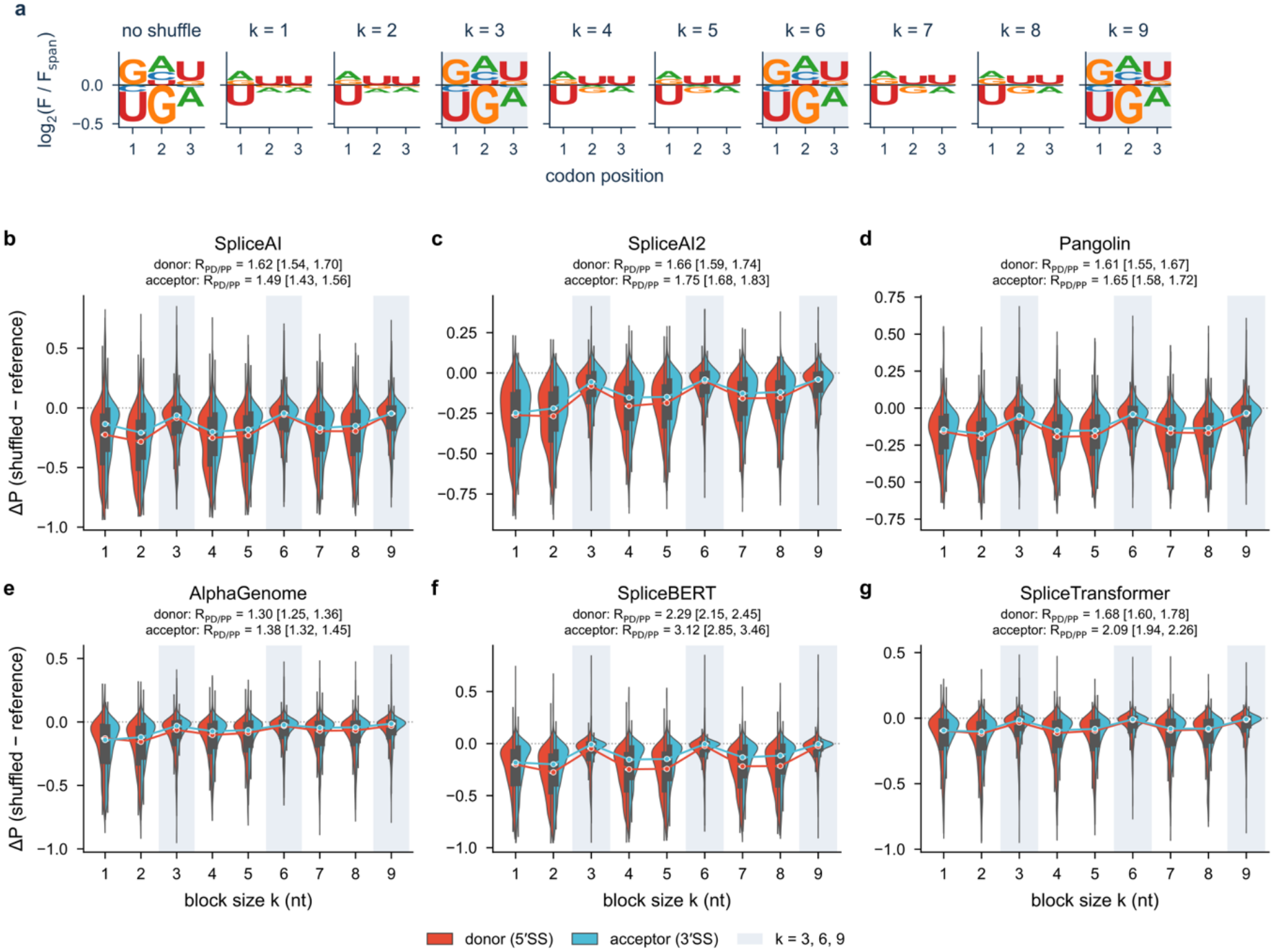
Block-shuffling assay of reading frame-associated model sensitivity. **a**, Codon-position nucleotide enrichment, log_2_(*F*/*F*_span_), before and after stop-free block shuffling; *F* and *F*_span_ denote position-specific and span-wide nucleotide frequencies. **b–g**, Shuffled-minus-reference donor and acceptor probability changes for SpliceAI, SpliceAI2, Pangolin, AlphaGenome, SpliceBERT and SpliceTransformer, respectively (n = 591 coding exons). Violins show exon-level means over ten shuffles per block size; lines connect medians. Inner boxes show medians and interquartile ranges, with 1.5-interquartile-range whiskers. Shading marks k = 3, 6, 9 nt. Annotations give *R*_PD/PP_, calculated from absolute changes as in Fig. 1c, with 95% exon-bootstrap confidence intervals.

**Extended Data Fig. 3.**
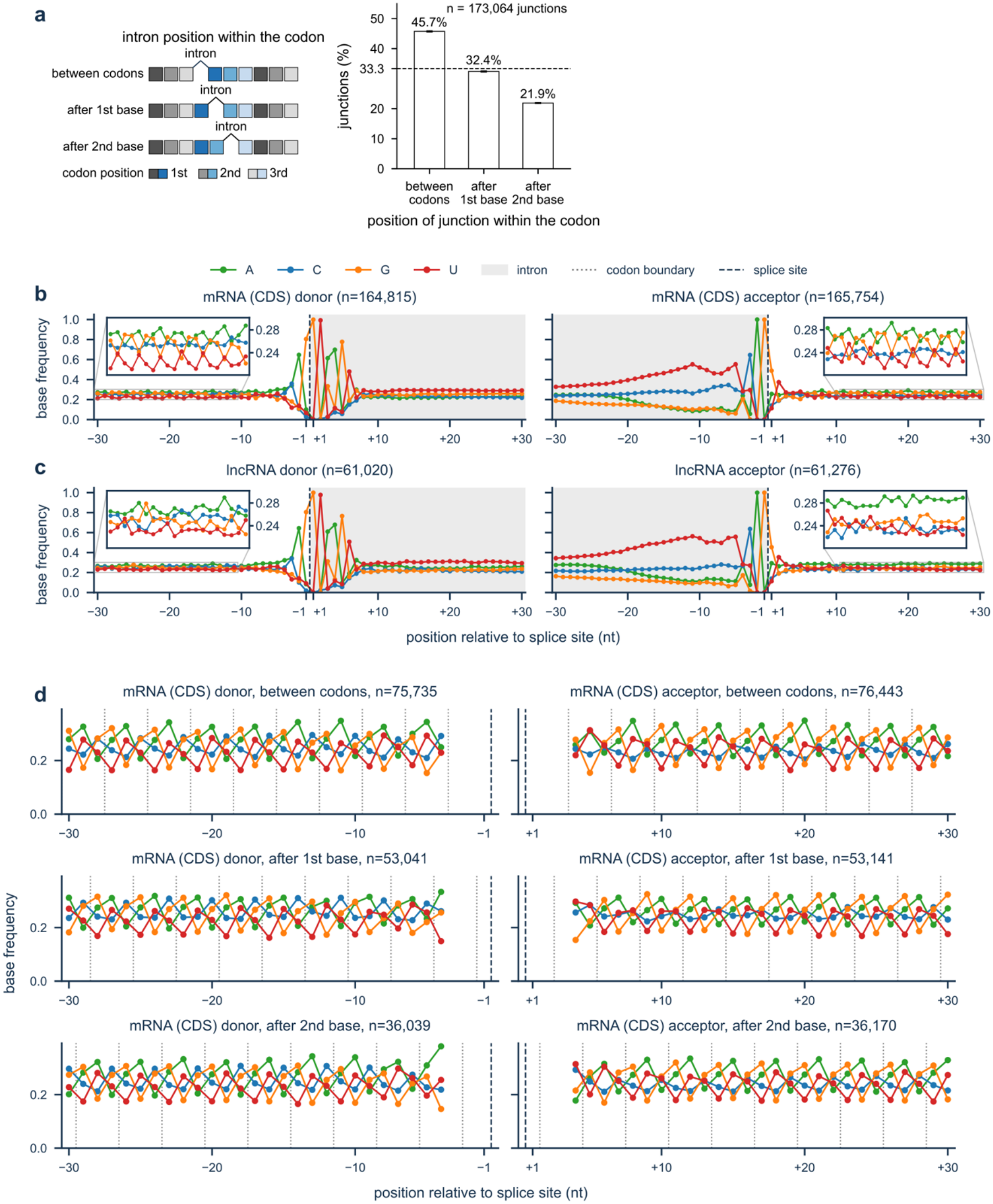
Splice-junction positions and nucleotide composition. **a**, Distribution of coding splice junctions between codons or after the first or second codon base (n = 173,064 junctions). Intron phase was calculated from the gene annotation file as the cumulative coding sequence length preceding the intron modulo 3. Error bars indicate 95% Wilson confidence intervals; the dashed line marks equal proportions. **b,c**, Nucleotide frequencies around coding mRNA (**b**) and lncRNA (**c**) splice sites. **d**, Coding-exon profiles grouped by the junction positions shown in **a**, excluding the three splice-site-adjacent exonic nucleotides. Insets enlarge exonic positions; sample sizes are indicated. Dotted and dashed lines mark codon boundaries and splice sites, respectively.

**Extended Data Fig. 4.**
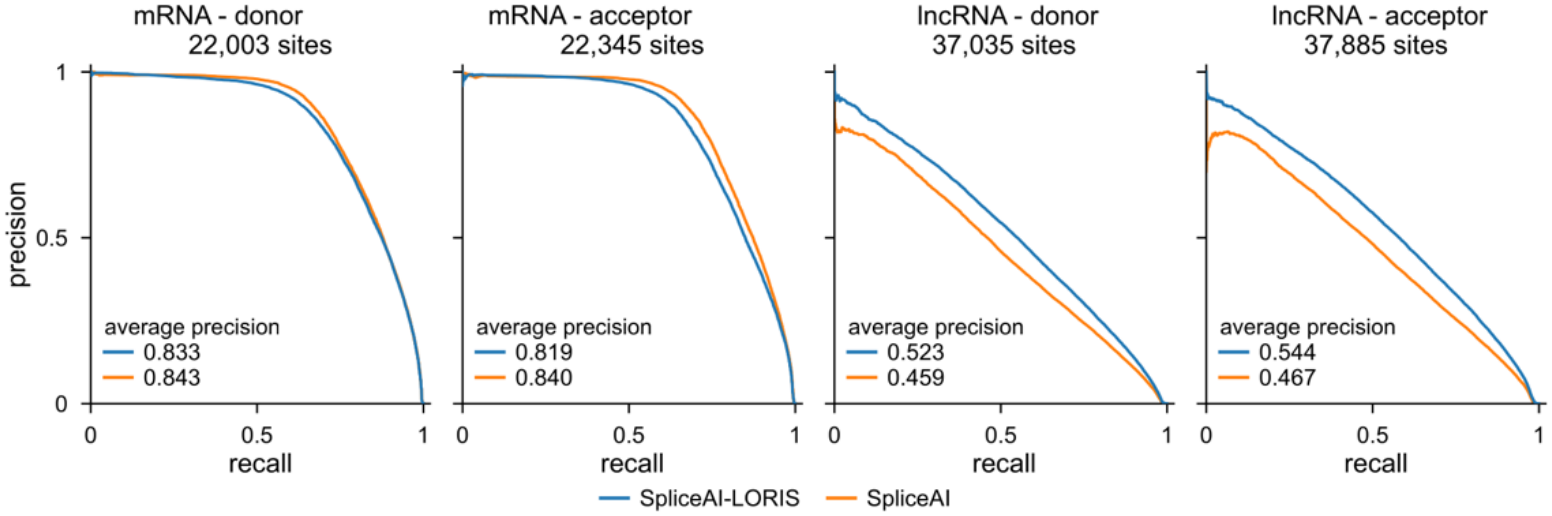
Splice-site prediction performance before and after LORIS fine-tuning. Precision–recall curves for donor and acceptor prediction on held-out mRNA and lncRNA chromosomes. Positive-site counts and average precision (AP) are indicated.

**Extended Data Fig. 5.**
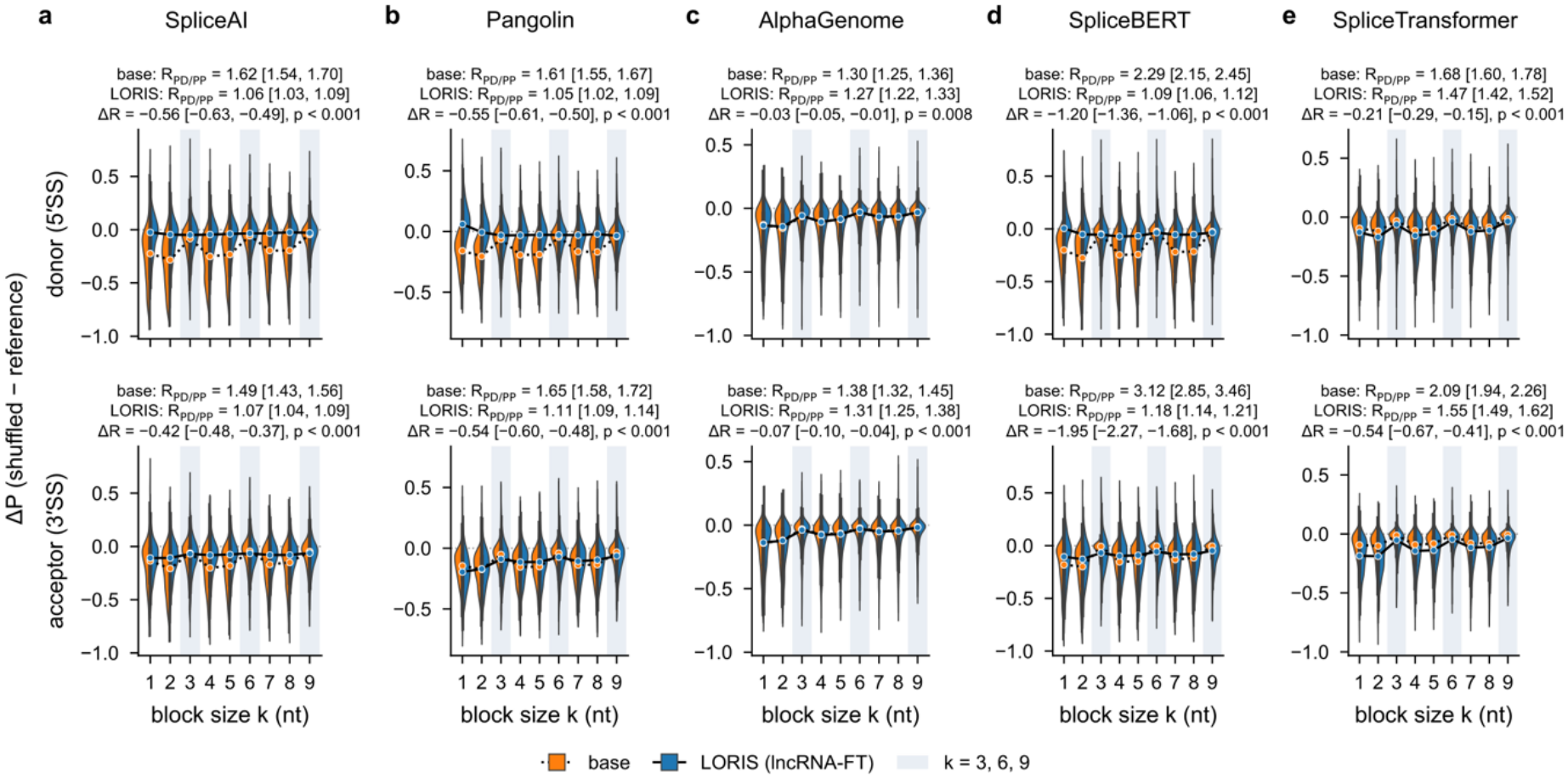
Block-shuffle responses before and after LORIS fine-tuning. **a–e**, Shuffled-minus-reference donor (top) and acceptor (bottom) probability changes for SpliceAI, Pangolin, AlphaGenome, SpliceBERT and SpliceTransformer, respectively (n = 591 coding exons). Split violins show per-exon means over ten shuffles per block size; orange and blue indicate base and LORIS models. Lines connect medians (dotted, base; solid, LORIS); inner boxes show medians and interquartile ranges, with 1.5-interquartile-range whiskers. Shading marks k = 3, 6, 9 nt. Annotations give *R*_PD/PP_, defined as in Fig. 1c and computed separately for donors and acceptors, and Δ*R* = *R*_LORIS_ − *R*_base_, with 95% confidence intervals from 2,000 exon-bootstrap resamples and unadjusted two-sided paired exon-bootstrap P values.

**Extended Data Fig. 6.**
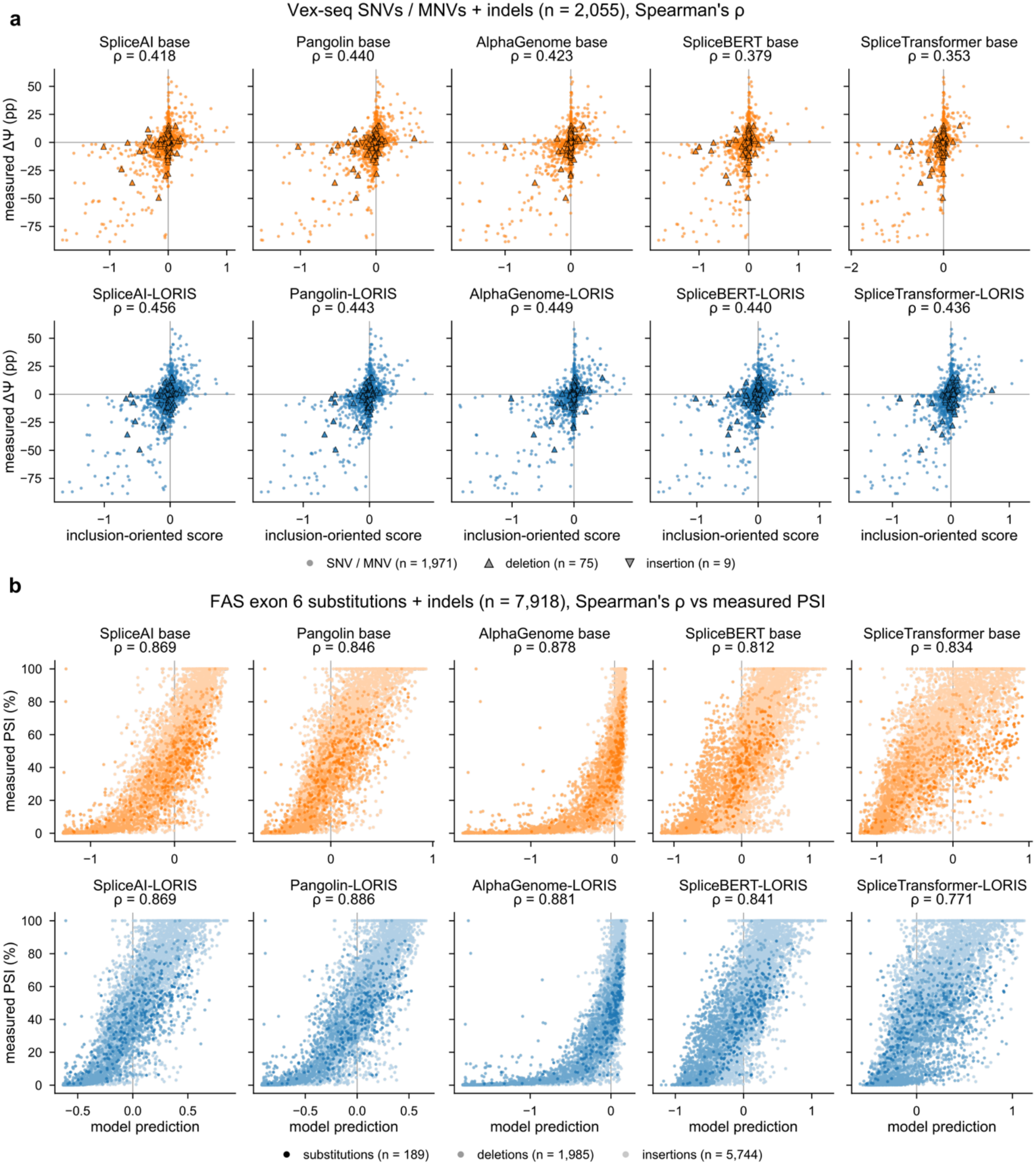
Predicted and measured effects in Vex-seq and FAS. Measured versus predicted effects in Vex-seq (top; n = 2,055 variants) and FAS exon 6 (bottom; n = 7,918). Columns show SpliceAI, Pangolin, AlphaGenome, SpliceBERT and SpliceTransformer; for each dataset, upper and lower rows show base and LORIS models, respectively. Each point represents one variant; annotated values give pooled Spearman’s correlations. Measured values are ΔΨ in percentage points for Vex-seq and percent spliced in for FAS.

**Extended Data Fig. 7.**
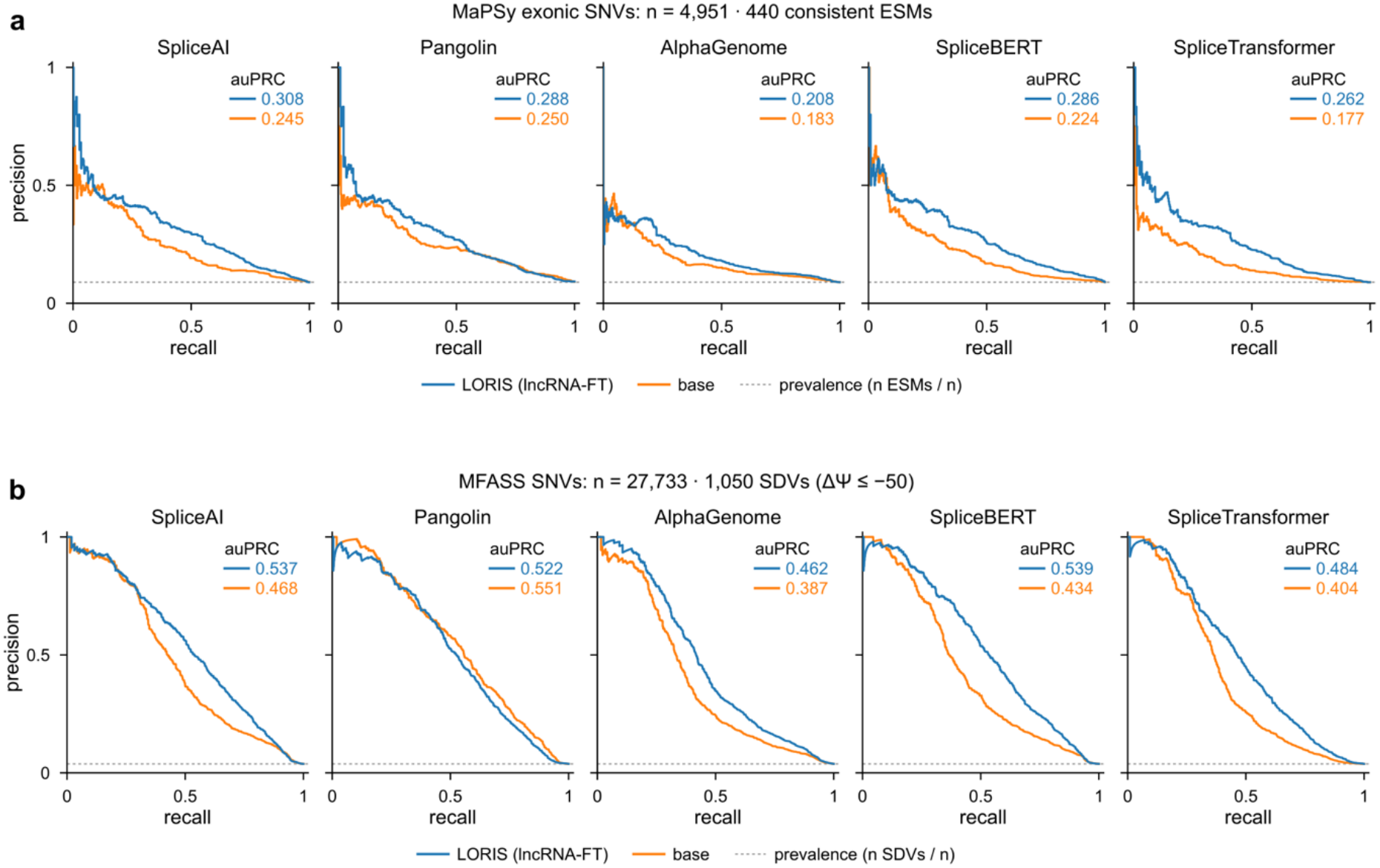
Splice-altering variant classification in MaPSy and MFASS. Precision–recall curves for MaPSy (top; 4,951 exonic SNVs, including 440 splicing mutations with concordant effects in vitro and in vivo) and MFASS (bottom; 27,733 SNVs, including 1,050 splice-disrupting variants with ΔΨ ≤ −50 percentage points). Columns show SpliceAI, Pangolin, AlphaGenome, SpliceBERT and SpliceTransformer. Blue and orange indicate LORIS and base models, respectively. Average precision is annotated; horizontal gray lines indicate positive-class prevalence.

**Extended Data Fig. 8.**
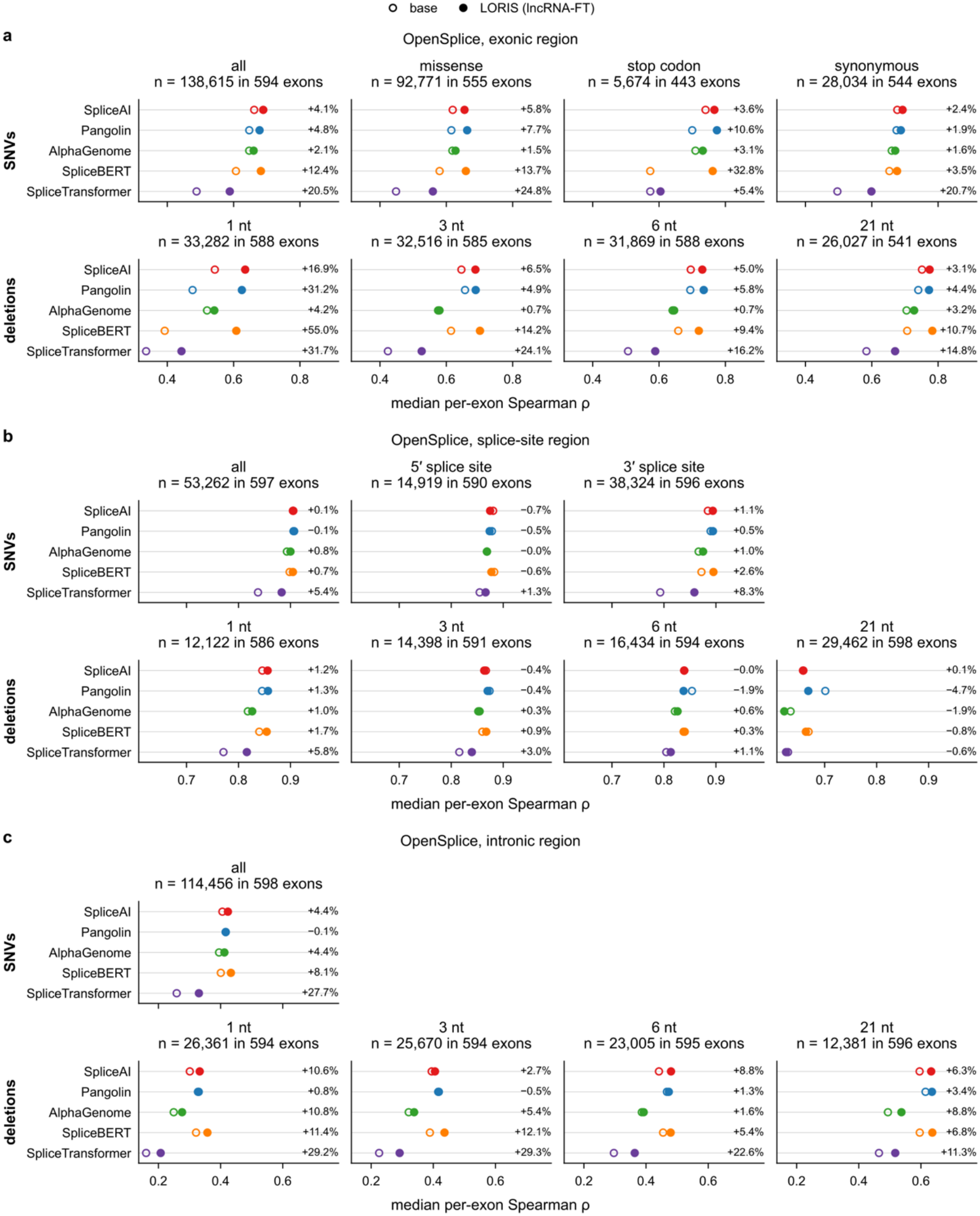
**OpenSplice performance by variant class and genomic region. a–c**, Median per-exon Spearman’s correlations between predicted and measured splicing in exonic (**a**), splice-site (**b**) and intronic (**c**) regions. Open and filled circles indicate base and LORIS models, respectively; percentages show relative changes after fine-tuning. Correlations require at least five variants per exon and a defined correlation within each group; counts are indicated. Stop-codon SNVs include stop-gain and stop-loss variants. Splice-site SNVs are additionally stratified by donor or acceptor proximity.

**Extended Data Fig. 9.**
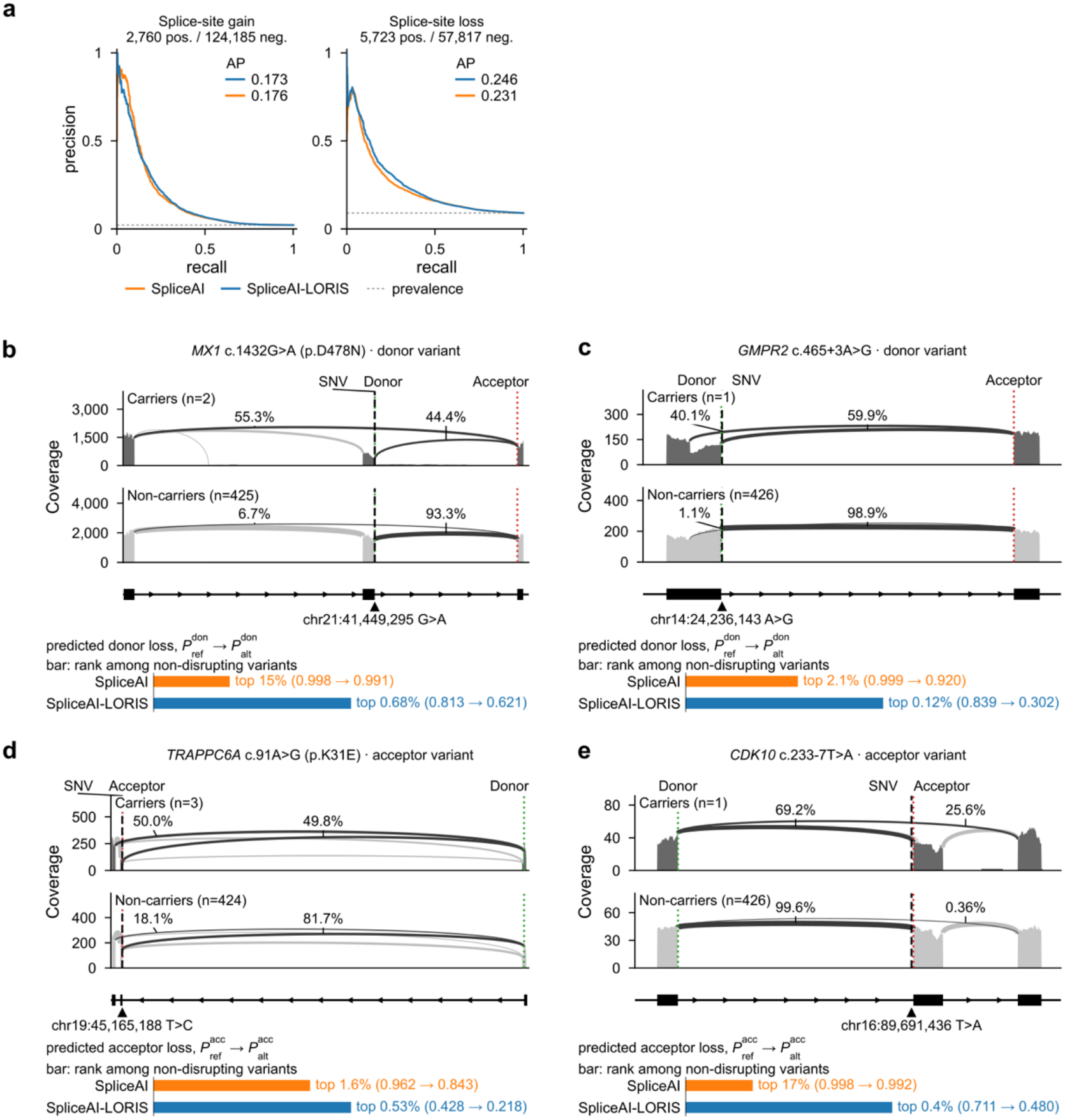
Prediction of rare-variant effects in lymphoblastoid cell lines. a, Precision–recall curves for rare-variant splice-site gains and losses in 427 LCLs; average precision (AP) is annotated. b–e, Four representative examples: MX1 (b; two carriers and 425 non-carriers), GMPR2 (c; one carrier and 426 non-carriers), TRAPPC6A (d; three carriers and 424 non-carriers) and CDK10 (e; one carrier and 426 non-carriers). Variants are exonic (b,d) or intronic (c,e) and affect donor (b,c) or acceptor (d,e) sites. All carriers are heterozygous. Coverage shows carrier means and non-carrier medians. Arc widths reflect mean junction-read counts. Dark arcs mark the affected junction and its main competitor, with percentages giving pooled junction usage at their shared anchor; light arcs mark other junctions. Triangles indicate the variants. Bars show −log₁₀(null rank) for SpliceAI (orange) and SpliceAI-LORIS (blue), where the null rank is the fraction of non-disrupting variant–site pairs of the same splice-site type with predicted losses at least as large as that of the case variant (loss-task negatives; n = 28,502 acceptor and 29,315 donor pairs). Predicted changes are Δ*P* = *P*_ALT_ − *P*_REF_. Ranks are annotated as “top x%”, with reference and alternate site probabilities in parentheses. Bar lengths are scaled within each panel. Coordinates are GRCh38.

## References

1. Jaganathan, K. et al. Predicting Splicing from Primary Sequence with Deep Learning. Cell 176, 535–548.e24 (2019).

2. Cheng, J. et al. MMSplice: modular modeling improves the predictions of genetic variant effects on splicing. Genome Biology 20, 48 (2019).

3. Zeng, T. & Li, Y. I. Predicting RNA splicing from DNA sequence using Pangolin. Genome Biology 23, 103 (2022).

4. Chen, K. et al. Self-supervised learning on millions of primary RNA sequences from 72 vertebrates improves sequence-based RNA splicing prediction. Briefings in Bioinformatics 25, bbae163 (2024).

5. You, N. et al. SpliceTransformer predicts tissue-specific splicing linked to human diseases. Nat Commun 15, 9129 (2024).

6. Jaganathan, K. et al. A unified framework for quantitative splicing and transcript prediction. 2026.10.08.757673 Preprint at 10.64898/2026.10.08.757673 (2026).

7. Nagai, M., Murphy, A. E., Rizzo, K. & Koo, P. K. Toward generalizable and interpretable AI in regulatory genomics. Nat Genet 58, 1787–1802 (2026).

8. Liu, S., Zhang, W. & Regev, O. Interpretable distillation reveals that deep learning splicing models suffer from pervasive confounders and blind spots. Genome Biol 27, 264 (2026).

9. Avsec, Ž., et al. Advancing regulatory variant effect prediction with AlphaGenome. Nature 649, 1206–1218 (2026).

10. Quarantani, G. et al. OpenSplice: the impact of half a million mutations on the alternative splicing of 600 human exons. 2026.05.22.727141 Preprint at 10.64898/2026.05.22.727141 (2026).

11. Long, M., Rosenberg, C. & Gilbert, W. Intron phase correlations and the evolution of the intron/exon structure of genes. Proceedings of the National Academy of Sciences 92, 12495–12499 (1995).

12. Adamson, S. I., Zhan, L. & Graveley, B. R. Vex-seq: high-throughput identification of the impact of genetic variation on pre-mRNA splicing efficiency. Genome Biology 19, 71 (2018).

13. Yeo, G. & Burge, C. B. Maximum entropy modeling of short sequence motifs with applications to RNA splicing signals. J. Comput. Biol. 11, 377–394 (2004).

14. Baeza-Centurión, P. et al. Deep indel mutagenesis reveals the regulatory and modulatory architecture of alternative exon splicing. Nat Commun 16, 8117 (2025).

15. Cheung, R. et al. A Multiplexed Assay for Exon Recognition Reveals that an Unappreciated Fraction of Rare Genetic Variants Cause Large-Effect Splicing Disruptions. Molecular Cell 73, 183–194.e8 (2019).

16. Soemedi, R. et al. Pathogenic variants that alter protein code often disrupt splicing. Nature Genetics 49, 848–855 (2017).

17. Loshchilov, I. & Hutter, F. Decoupled Weight Decay Regularization. in International Conference on Learning Representations (2019).

18. Moore, J. E. et al. Expanded encyclopaedias of DNA elements in the human and mouse genomes. Nature 583, 699–710 (2020).

19. Auton, A. et al. A global reference for human genetic variation. Nature 526, 68–74 (2015).

20. Dobin, A. et al. STAR: ultrafast universal RNA-seq aligner. Bioinformatics 29, 15–21 (2013).

