## Supplementary Materials for "LORIS: learning from non-coding RNA reduces reading frame bias and improves splice-variant prediction"

*Corresponding author(s). E-mail(s): mengjiechen@uchicago.edu; jianzhou@uchicago.edu;

### Supplementary Figures

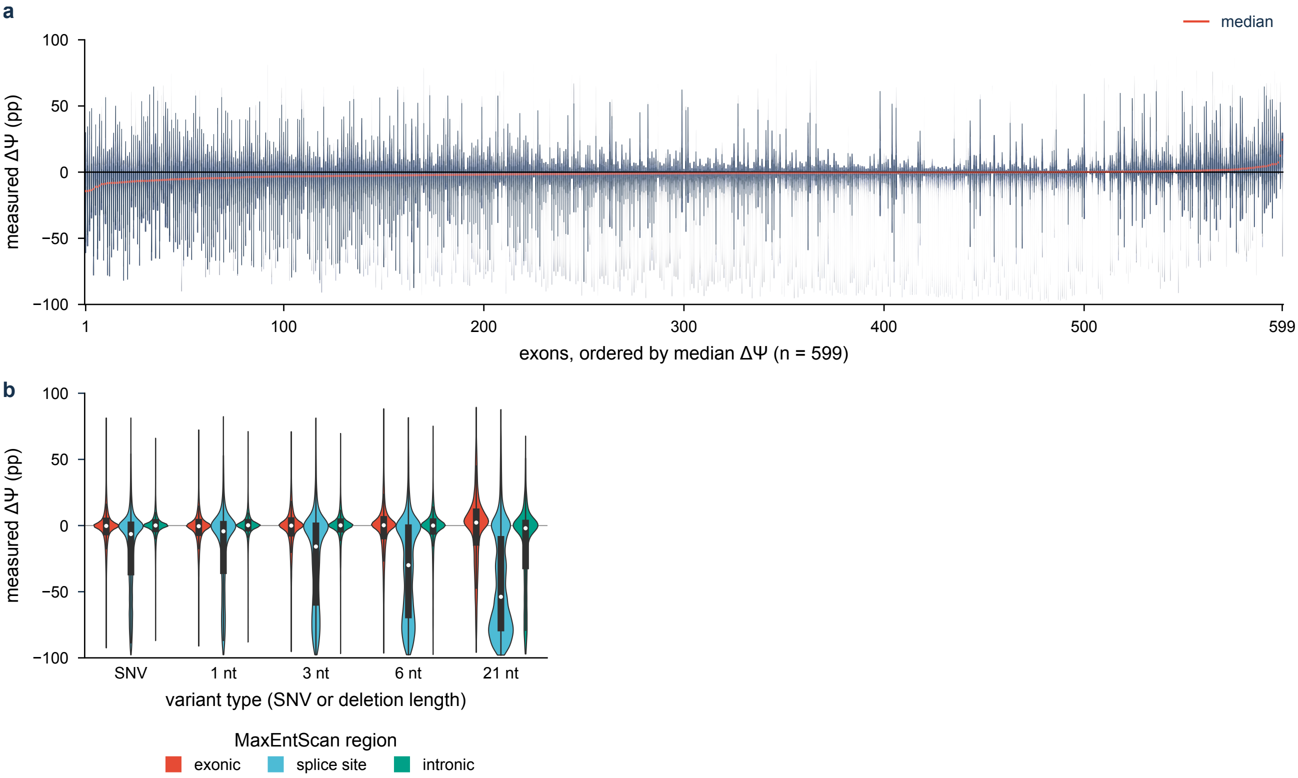

**Supplementary Figure 1 Measured OpenSplice effects across exons and genomic regions.** **a**, Measured $\Delta\Psi$ of 590,104 variants (306,343 SNVs and 283,761 deletions) for each of 599 exons, ordered by exon median. **b**, $\Delta\Psi$ by variant type and MaxEntScan region; splice site, any variant base in the donor (9-nt) or acceptor (23-nt) MaxEntScan window. Violins show distributions. Inner boxes show interquartile ranges, with whiskers to observations within 1.5 times the interquartile range of the box bounds. Medians are red marks (**a**) or white dots (**b**). $\Delta\Psi$, variant minus wild-type PSI, in percentage points.

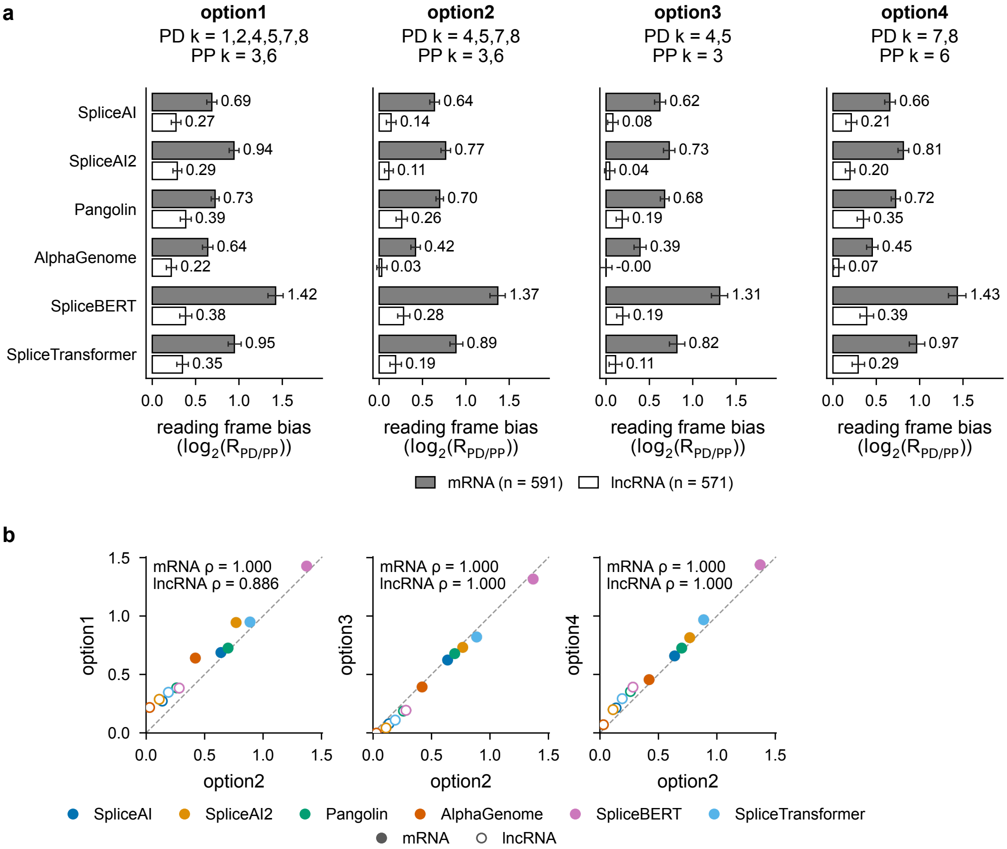

**Supplementary Figure 2 Comparison of alternative reading frame bias calculations.** **a**, Bias scores, $\log_2(R_{\mathrm{PD/PP}})$, of six base models, using four PD/PP block-size selections: option 1, {1, 2, 4, 5, 7, 8}/{3, 6}; option 2, {4, 5, 7, 8}/{3, 6}; option 3, {4, 5}/{3}; option 4, {7, 8}/{6}. Coding mRNA and lncRNA groups contain 591 and 571 exons, respectively. Error bars indicate 95% exon-bootstrap confidence intervals. Option 2 is used subsequently. **b**, Options 1, 3 and 4 against option 2. Each point is one model's score for coding mRNA (filled) or lncRNA (open) exons; dashed lines mark equality. Spearman's $\rho$ across the six models is annotated for each group.

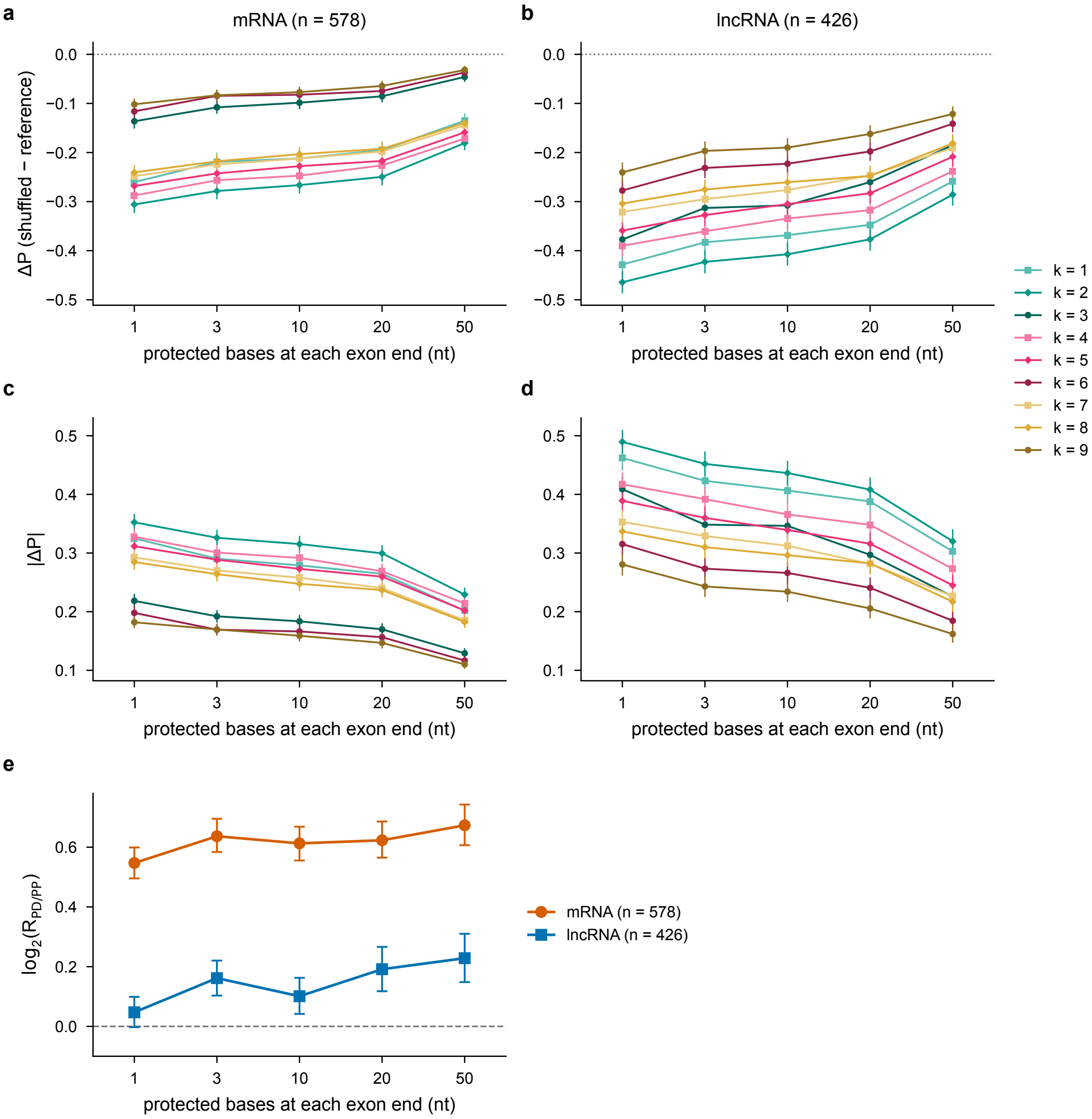

**Supplementary Figure 3 Sensitivity analysis of protected exon-end bases in the shuffle-based reading frame bias test.** SpliceAI responses when 1, 3, 10, 20 or 50 nt at each exon end are kept fixed during block shuffling; 3 nt is used in the main analyses (Fig. 1g). Exons shorter than 150 nt are excluded because they are not long enough for the larger margins (13 of the 591 coding mRNA and 145 of the 571 lncRNA exons in Fig. 1g), so the same 578 coding mRNA and 426 lncRNA exons are used at every setting; values at 3 nt therefore differ slightly from Fig. 1g. **a,b**, Shuffled-minus-reference probability changes ($\Delta P$) for block sizes $k = 1$–$9$ in coding mRNA (**a**) and lncRNA (**b**) exons; dotted lines, $\Delta P = 0$. **c,d**, As in **a,b**, for $|\Delta P|$. In **a–d**, each exon's value is the mean over ten shuffles per block size, averaged over donor and acceptor; points, means over exons; error bars, 95% confidence intervals ($1.96 \times$ s.e.m.). **e**, Bias score, $\log_2(R_{\mathrm{PD/PP}})$. Points, pooled donor and acceptor scores; error bars, 95% exon-bootstrap confidence intervals; dashed line, $\log_2(R_{\mathrm{PD/PP}}) = 0$.

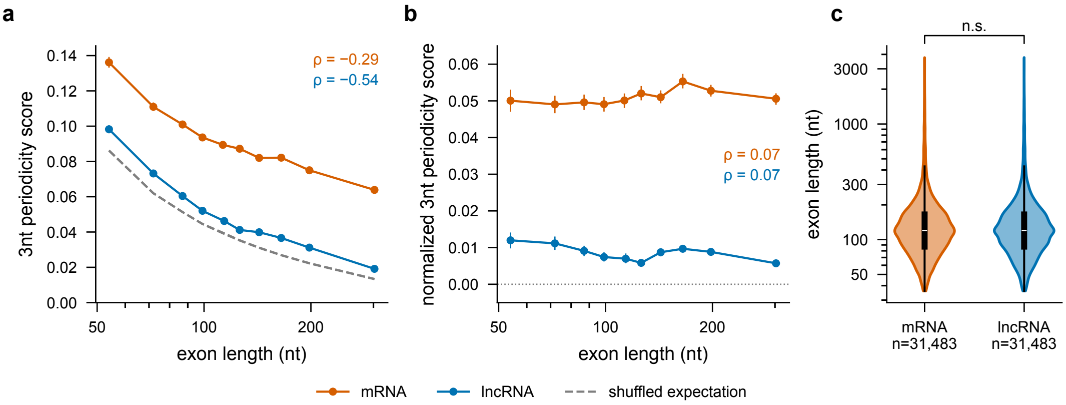

**Supplementary Figure 4 3-nt periodicity score and exon length.** Length-matched coding mRNA (orange) and lncRNA (blue) exons of Fig. 1f ($n = 31{,}483$ each). **a**, Raw 3-nt periodicity score ($S_{3\mathrm{nt}}$) against exon length; dashed line, shuffled expectation. **b**, Normalized score (raw minus shuffled expectation); dotted line, 0. Points, exon-length decile means (log scale); error bars, 95% bootstrap confidence intervals. Spearman's $\rho$ is computed across exons; for **b**, one shuffle per exon gives $\rho = 0.10$ (mRNA) and 0.11 (lncRNA). **c**, Exon lengths of the matched sets; n.s., two-sided Kolmogorov–Smirnov $P = 0.75$.

### Supplementary Tables

**Supplementary Table 1** Performance of SpliceAI, three control training recipes and SpliceAI-LORIS on five splicing MPRA benchmarks. mRNA-FT (control) and lncRNA-FT (control): SpliceAI fine-tuned on GTEx mRNA genes or GENCODE lncRNA genes from chromosomes SpliceAI did not train on (chr3, 5, 7 and 9), with matched window counts (47,465 and 46,369). joint-train (control): SpliceAI-10k trained from scratch on mRNA and lncRNA genes together. Each model is a five-member ensemble scored at the splice site. OpenSplice: $\rho_{\text{all}}$, the pooled Spearman's $\rho$ between the predicted $\Delta$ and the measured $\Delta\Psi$ over all 590,104 variants (SNVs and 1, 3, 6 and 21 nt deletions, 599 exons). Vex-seq: $\rho_{\text{all}}$ versus the measured $\Delta\Psi$ over all 2,055 variants. FAS exon 6: $\rho_{\text{all}}$ between the predicted $\Delta$ and the measured PSI over all 7,918 variants (substitutions, insertions and deletions). MaPSy: average precision (AP) for the 440 consistent exonic splicing mutations (ESMs) among the 4,951 CAGI5 training SNVs. MFASS: AP for the 1,050 splice-disrupting variants (SDVs; $\Delta\Psi \leq -50$ pp) among 27,733 SNVs. The best model per benchmark is in bold.

| Benchmark | Metric | $n$ | SpliceAI | mRNA-FT (control) | joint-train (control) | lncRNA-FT (control) | SpliceAI-LORIS |
|---|---|---:|:---:|:---:|:---:|:---:|:---:|
| OpenSplice | $\rho_{\text{all}}$ | 590,104 | 0.6285 | 0.6348 | 0.6506 | 0.6763 | **0.6799** |
| Vex-seq | $\rho_{\text{all}}$ | 2,055 | 0.4183 | 0.4373 | 0.4392 | 0.4494 | **0.4561** |
| FAS exon 6 | $\rho_{\text{all}}$ | 7,918 | 0.8686 | 0.8590 | **0.8830** | 0.8713 | 0.8691 |
| MaPSy | AP | 4,951 | 0.2447 | 0.2319 | 0.2515 | 0.2920 | **0.3077** |
| MFASS | AP | 27,733 | 0.4684 | 0.4676 | 0.4967 | **0.5409** | 0.5373 |

**Supplementary Table 2** Performance of the five base and LORIS (lncRNA-FT) model pairs on five splicing benchmarks: the values in Fig. 2d. OpenSplice: $\rho_{\text{all}}$, the pooled Spearman's $\rho$ between the predicted $\Delta$ and the measured $\Delta\Psi$ over all 590,104 variants (SNVs and 1, 3, 6 and 21 nt deletions, 599 exons). Vex-seq: $\rho_{\text{all}}$ versus the measured $\Delta\Psi$ over all 2,055 variants. FAS exon 6: $\rho_{\text{all}}$ between the signed score and the measured PSI over all 7,918 variants (substitutions, insertions and deletions); the Pangolin base is the official Pangolin (v2 weights) re-scored with our pipeline. MaPSy: average precision (AP) for the 440 consistent exonic splicing mutations (ESMs) among the 4,951 CAGI5 training SNVs. MFASS: AP for the 1,050 splice-disrupting variants (SDVs; $\Delta\Psi \leq -50$ pp) among 27,733 SNVs. AlphaGenome: scored locally on 16,384-nt inputs (base and LORIS). The higher of base and LORIS is in bold.

| | | | SpliceAI | | Pangolin | | AlphaGenome | | SpliceBERT | | SpliceTransformer | |
|---|---|---|---|---|---|---|---|---|---|---|---|---|
| Benchmark | Metric | $n$ | base | LORIS | base | LORIS | base | LORIS | base | LORIS | base | LORIS |
| OpenSplice | $\rho_{\text{all}}$ | 590,104 | 0.6285 | **0.6799** | 0.6530 | **0.6718** | 0.6079 | **0.6381** | 0.5925 | **0.6746** | 0.5268 | **0.5896** |
| Vex-seq | $\rho_{\text{all}}$ | 2,055 | 0.4183 | **0.4561** | 0.4395 | **0.4429** | 0.4230 | **0.4488** | 0.3789 | **0.4405** | 0.3528 | **0.4358** |
| FAS exon 6 | $\rho_{\text{all}}$ | 7,918 | 0.8686 | **0.8691** | 0.8460 | **0.8856** | 0.8782 | **0.8805** | 0.8122 | **0.8406** | **0.8345** | 0.7711 |
| MaPSy | AP | 4,951 | 0.2447 | **0.3077** | 0.2502 | **0.2878** | 0.1827 | **0.2076** | 0.2242 | **0.2860** | 0.1765 | **0.2625** |
| MFASS | AP | 27,733 | 0.4684 | **0.5373** | **0.5506** | 0.5221 | 0.3870 | **0.4616** | 0.4342 | **0.5387** | 0.4044 | **0.4837** |

**Supplementary Table 3** OpenSplice performance of the five base and LORIS (lncRNA-FT) model pairs, all regions pooled and per MaxEntScan region: the pooled Spearman's $\rho$ between the predicted $\Delta$ and the measured $\Delta\Psi$, all variants of a group pooled across exons (the counterpart of the median per-exon $\rho$ in Extended Data Fig. 8). $n$ and exons, the variants and exons of each group (the pooled $\rho$ uses all of them). Exon counts vary because an exon without variants of a group is excluded from it: non-coding exons from the coding classes, short exons from the exonic groups (most often the longer deletions), and a few sparsely measured exons from some groups. Each model has a base and a LORIS (lncRNA-FT) column, the higher of the two in bold; the best of each row across models underlined.

| | | | SpliceAI | | Pangolin | | AlphaGenome | | SpliceBERT | | SpliceTransformer | |
|---|---|---|---|---|---|---|---|---|---|---|---|---|
| Variant group | $n$ | exons | base | LORIS | base | LORIS | base | LORIS | base | LORIS | base | LORIS |
| *all regions pooled* | | | | | | | | | | | | |
| all SNVs | 306,343 | 599 | 0.6007 | **0.6434** | 0.6200 | **0.6349** | 0.5698 | **0.6027** | 0.5557 | **0.6360** | 0.4941 | **0.5692** |
| missense | 99,518 | 556 | 0.5777 | **0.6324** | 0.5956 | **0.6245** | 0.5506 | **0.5881** | 0.5215 | **0.6249** | 0.4419 | **0.5382** |
| stop codon | 6,370 | 548 | 0.5685 | **0.6750** | 0.5510 | **0.6430** | 0.5526 | **0.6100** | 0.3902 | **0.6595** | 0.4044 | **0.4976** |
| synonymous | 30,024 | 554 | 0.6183 | **0.6625** | 0.6408 | **0.6521** | 0.5841 | **0.6201** | 0.5791 | **0.6508** | 0.4780 | **0.5801** |
| 1 nt del. | 71,810 | 599 | 0.4517 | **0.5568** | 0.4535 | **0.5393** | 0.4661 | **0.4998** | 0.3854 | **0.5364** | 0.3228 | **0.3994** |
| 3 nt del. | 72,638 | 598 | 0.5967 | **0.6555** | 0.6436 | **0.6477** | 0.5618 | **0.5962** | 0.5938 | **0.6606** | 0.4611 | **0.5317** |
| 6 nt del. | 71,340 | 599 | 0.6667 | **0.7221** | 0.7097 | **0.7150** | 0.6382 | **0.6713** | 0.6476 | **0.7183** | 0.5578 | **0.6197** |
| 21 nt del. | 67,973 | 599 | 0.7803 | **0.8167** | **0.8171** | 0.8083 | 0.7624 | **0.7862** | 0.7608 | **0.8138** | 0.7374 | **0.7650** |
| *exonic* | | | | | | | | | | | | |
| all SNVs | 138,620 | 596 | 0.5848 | **0.6368** | 0.5983 | **0.6287** | 0.5596 | **0.5948** | 0.5303 | **0.6299** | 0.4590 | **0.5470** |
| missense | 92,773 | 556 | 0.5540 | **0.6121** | 0.5712 | **0.6038** | 0.5287 | **0.5672** | 0.4957 | **0.6038** | 0.4138 | **0.5123** |
| stop codon | 5,940 | 545 | 0.5583 | **0.6679** | 0.5364 | **0.6341** | 0.5451 | **0.6041** | 0.3830 | **0.6537** | 0.3891 | **0.4789** |
| synonymous | 28,049 | 553 | 0.6037 | **0.6497** | 0.6259 | **0.6399** | 0.5737 | **0.6106** | 0.5639 | **0.6374** | 0.4614 | **0.5644** |
| 1 nt del. | 33,291 | 595 | 0.3663 | **0.5359** | 0.3221 | **0.5103** | 0.4341 | **0.4733** | 0.2337 | **0.4837** | 0.2169 | **0.3116** |
| 3 nt del. | 32,542 | 594 | 0.5462 | **0.6235** | 0.5971 | **0.6118** | 0.5165 | **0.5551** | 0.5433 | **0.6285** | 0.3686 | **0.4476** |
| 6 nt del. | 31,881 | 592 | 0.6000 | **0.6758** | 0.6437 | **0.6603** | 0.5616 | **0.6079** | 0.5633 | **0.6659** | 0.4226 | **0.5116** |
| 21 nt del. | 26,123 | 582 | 0.6750 | **0.7352** | **0.7212** | 0.7206 | 0.6442 | **0.6876** | 0.6265 | **0.7408** | 0.5613 | **0.6457** |
| *splice site* | | | | | | | | | | | | |
| *donor + acceptor* | | | | | | | | | | | | |
| all SNVs | 53,266 | 598 | 0.8025 | **0.8292** | **0.8307** | 0.8217 | 0.7723 | **0.8007** | 0.7757 | **0.8277** | 0.7482 | **0.7975** |
| 1 nt del. | 12,150 | 597 | 0.7616 | **0.7973** | **0.7919** | 0.7918 | 0.7362 | **0.7619** | 0.7471 | **0.7970** | 0.6816 | **0.7363** |
| 3 nt del. | 14,417 | 598 | 0.7673 | **0.7985** | **0.8010** | 0.7931 | 0.7420 | **0.7683** | 0.7554 | **0.7969** | 0.7093 | **0.7558** |
| 6 nt del. | 16,446 | 598 | 0.7211 | **0.7634** | **0.7577** | 0.7503 | 0.6908 | **0.7186** | 0.6949 | **0.7519** | 0.6641 | **0.7161** |
| 21 nt del. | 29,463 | 599 | 0.5145 | **0.6170** | 0.5791 | **0.5830** | 0.4512 | **0.4764** | 0.4702 | **0.5700** | 0.3936 | **0.5079** |
| *5′ splice site (donor)* | | | | | | | | | | | | |
| SNVs | 14,934 | 597 | 0.7640 | **0.7942** | **0.7981** | 0.7821 | 0.7481 | **0.7688** | 0.7439 | **0.7863** | 0.7190 | **0.7599** |
| 1 nt del. | 3,651 | 591 | 0.7157 | **0.7572** | **0.7483** | 0.7451 | 0.6967 | **0.7193** | 0.6956 | **0.7437** | 0.6620 | **0.7049** |
| 3 nt del. | 4,782 | 593 | 0.6722 | **0.7226** | **0.7067** | 0.7057 | 0.6370 | **0.6588** | 0.6406 | **0.6973** | 0.5952 | **0.6574** |
| 6 nt del. | 5,794 | 597 | 0.6297 | **0.6898** | **0.6724** | 0.6716 | 0.5866 | **0.6070** | 0.5857 | **0.6596** | 0.5375 | **0.6112** |
| 21 nt del. | 11,642 | 598 | 0.3813 | **0.5073** | 0.4350 | **0.4667** | 0.2870 | **0.3054** | 0.2987 | **0.4223** | 0.2095 | **0.3505** |
| *3′ splice site (acceptor)* | | | | | | | | | | | | |
| SNVs | 38,332 | 598 | 0.7739 | **0.8077** | **0.8049** | 0.7988 | 0.7345 | **0.7678** | 0.7395 | **0.8054** | 0.7056 | **0.7694** |
| 1 nt del. | 8,499 | 597 | 0.7062 | **0.7517** | 0.7432 | **0.7459** | 0.6704 | **0.7012** | 0.6875 | **0.7542** | 0.5876 | **0.6620** |
| 3 nt del. | 9,635 | 598 | 0.7485 | **0.7878** | **0.7889** | 0.7830 | 0.7118 | **0.7454** | 0.7322 | **0.7892** | 0.6722 | **0.7377** |
| 6 nt del. | 10,652 | 597 | 0.7323 | **0.7762** | **0.7683** | 0.7627 | 0.6976 | **0.7306** | 0.7026 | **0.7671** | 0.6766 | **0.7348** |
| 21 nt del. | 17,821 | 598 | 0.5855 | **0.6778** | **0.6546** | 0.6455 | 0.5330 | **0.5638** | 0.5547 | **0.6486** | 0.4875 | **0.5893** |
| *intronic* | | | | | | | | | | | | |
| all SNVs | 114,457 | 599 | 0.3842 | **0.4206** | 0.4038 | **0.4093** | 0.3488 | **0.3839** | 0.3482 | **0.4136** | 0.2825 | **0.3361** |
| 1 nt del. | 26,369 | 598 | 0.2464 | **0.3104** | 0.3008 | **0.3026** | 0.2316 | **0.2672** | 0.2599 | **0.3274** | 0.1242 | **0.1773** |
| 3 nt del. | 25,679 | 598 | 0.3284 | **0.3883** | **0.3824** | 0.3769 | 0.2832 | **0.3240** | 0.3386 | **0.4087** | 0.1855 | **0.2564** |
| 6 nt del. | 23,013 | 597 | 0.3770 | **0.4462** | **0.4497** | 0.4485 | 0.3432 | **0.3781** | 0.3895 | **0.4642** | 0.2644 | **0.3301** |
| 21 nt del. | 12,387 | 598 | 0.5121 | **0.5735** | 0.5752 | **0.5770** | 0.4443 | **0.5037** | 0.4840 | **0.5729** | 0.4130 | **0.4605** |

**Supplementary Table 4** As Supplementary Table 2, with each variant scored on the logit scale: $\mathrm{logit}(\mathrm{ALT}) - \mathrm{logit}(\mathrm{REF})$ summed over the exon's two annotated sites, the member-mean probabilities clipped to [0.0001, 0.9999]. The higher of base and LORIS is in bold.

| | | | SpliceAI | | Pangolin | | AlphaGenome | | SpliceBERT | | SpliceTransformer | |
|---|---|---|---|---|---|---|---|---|---|---|---|---|
| Benchmark | Metric | $n$ | base | LORIS | base | LORIS | base | LORIS | base | LORIS | base | LORIS |
| OpenSplice | $\rho_{\mathrm{all}}$ | 590,104 | 0.6498 | **0.6871** | 0.6597 | **0.6764** | 0.6441 | **0.6608** | 0.6256 | **0.6834** | 0.5422 | **0.6020** |
| Vex-seq | $\rho_{\mathrm{all}}$ | 2,055 | 0.4318 | **0.4630** | 0.4510 | **0.4511** | 0.4525 | **0.4662** | 0.4049 | **0.4607** | 0.3636 | **0.4417** |
| FAS exon 6 | $\rho_{\mathrm{all}}$ | 7,918 | 0.8676 | **0.8694** | 0.8463 | **0.8853** | 0.8804 | **0.8858** | 0.8142 | **0.8445** | **0.8405** | 0.7755 |
| MaPSy | AP | 4,951 | 0.2683 | **0.2778** | **0.2564** | 0.2561 | 0.2231 | **0.2425** | 0.2132 | **0.2731** | 0.1959 | **0.2457** |
| MFASS | AP | 27,733 | 0.4846 | **0.5179** | **0.5544** | 0.4971 | 0.4368 | **0.4937** | 0.4655 | **0.5182** | 0.4420 | **0.4834** |

**Supplementary Table 5** As Supplementary Table 3, with each variant scored on the logit scale: $\mathrm{logit(ALT)} - \mathrm{logit(REF)}$ summed over the exon's two annotated sites, the member-mean probabilities clipped to [0.0001, 0.9999]. Each model has a base and a LORIS (lncRNA-FT) column, the higher of the two in bold; the best of each row across models underlined.

| | | | SpliceAI | | Pangolin | | AlphaGenome | | SpliceBERT | | SpliceTransformer | |
|---|---|---|---|---|---|---|---|---|---|---|---|---|
| Variant group | $n$ | exons | base | LORIS | base | LORIS | base | LORIS | base | LORIS | base | LORIS |
| *all regions pooled* | | | | | | | | | | | | |
| all SNVs | 306,343 | 599 | 0.6253 | **0.6491** | 0.6298 | **0.6383** | 0.6114 | **0.6316** | 0.5997 | **0.6450** | 0.5165 | **0.5800** |
| missense | 99,518 | 556 | 0.5998 | **0.6356** | 0.6058 | **0.6243** | 0.5894 | **0.6135** | 0.5624 | **0.6309** | 0.4624 | **0.5454** |
| stop codon | 6,370 | 548 | 0.5992 | **0.6885** | 0.5842 | **0.6541** | 0.6075 | **0.6490** | 0.3761 | **0.6835** | 0.4434 | **0.5280** |
| synonymous | 30,024 | 554 | 0.6373 | **0.6639** | 0.6501 | **0.6508** | 0.6225 | **0.6448** | 0.6161 | **0.6561** | 0.4958 | **0.5881** |
| 1 nt del. | 71,810 | 599 | 0.4754 | **0.5619** | 0.4583 | **0.5419** | 0.5020 | **0.5204** | 0.4011 | **0.5449** | 0.3416 | **0.4127** |
| 3 nt del. | 72,638 | 598 | 0.6225 | **0.6620** | 0.6508 | **0.6526** | 0.6004 | **0.6199** | 0.6356 | **0.6710** | 0.4826 | **0.5422** |
| 6 nt del. | 71,340 | 599 | 0.6977 | **0.7320** | 0.7175 | **0.7201** | 0.6776 | **0.6955** | 0.6915 | **0.7305** | 0.5796 | **0.6338** |
| 21 nt del. | 67,973 | 599 | 0.8149 | **0.8298** | 0.8193 | **0.8207** | 0.7959 | **0.8087** | 0.7971 | **0.8281** | 0.7629 | **0.7887** |
| *exonic* | | | | | | | | | | | | |
| all SNVs | 138,620 | 596 | 0.6057 | **0.6421** | 0.6084 | **0.6308** | 0.5996 | **0.6224** | 0.5634 | **0.6372** | 0.4787 | **0.5570** |
| missense | 92,773 | 556 | 0.5764 | **0.6150** | 0.5816 | **0.6033** | 0.5679 | **0.5930** | 0.5359 | **0.6100** | 0.4332 | **0.5195** |
| stop codon | 5,940 | 545 | 0.5870 | **0.6841** | 0.5709 | **0.6478** | 0.5993 | **0.6441** | 0.3646 | **0.6797** | 0.4277 | **0.5112** |
| synonymous | 28,049 | 553 | 0.6226 | **0.6507** | 0.6352 | **0.6385** | 0.6138 | **0.6359** | 0.6002 | **0.6424** | 0.4788 | **0.5721** |
| 1 nt del. | 33,291 | 595 | 0.3878 | **0.5442** | 0.3334 | **0.5148** | 0.4718 | **0.4969** | 0.2293 | **0.4990** | 0.2314 | **0.3288** |
| 3 nt del. | 32,542 | 594 | 0.5659 | **0.6300** | 0.6055 | **0.6166** | 0.5574 | **0.5800** | 0.5775 | **0.6389** | 0.3878 | **0.4574** |
| 6 nt del. | 31,881 | 592 | 0.6285 | **0.6851** | 0.6538 | **0.6625** | 0.6071 | **0.6339** | 0.6058 | **0.6757** | 0.4425 | **0.5275** |
| 21 nt del. | 26,123 | 582 | 0.7097 | **0.7482** | **0.7360** | 0.7329 | 0.6891 | **0.7179** | 0.6748 | **0.7530** | 0.5885 | **0.6643** |
| *splice site* | | | | | | | | | | | | |
| *donor + acceptor* | | | | | | | | | | | | |
| all SNVs | 53,266 | 598 | 0.8276 | **0.8395** | **0.8423** | 0.8288 | 0.8113 | **0.8256** | 0.8192 | **0.8349** | 0.7757 | **0.8132** |
| 1 nt del. | 12,150 | 597 | 0.7729 | **0.7890** | 0.7656 | **0.7823** | 0.7553 | **0.7683** | 0.7716 | **0.7909** | 0.6956 | **0.7402** |
| 3 nt del. | 14,417 | 598 | 0.7899 | **0.7955** | 0.7704 | **0.7887** | 0.7630 | **0.7777** | 0.7838 | **0.7950** | 0.7294 | **0.7653** |
| 6 nt del. | 16,446 | 598 | 0.7495 | **0.7511** | 0.7235 | **0.7399** | 0.7120 | **0.7284** | 0.7317 | **0.7483** | 0.6891 | **0.7194** |
| 21 nt del. | 29,463 | 599 | **0.5791** | 0.5731 | 0.5371 | **0.5451** | 0.4781 | **0.5045** | 0.5297 | **0.5642** | 0.4373 | **0.4976** |
| *5′ splice site (donor)* | | | | | | | | | | | | |
| SNVs | 14,934 | 597 | **0.8020** | 0.8012 | **0.8148** | 0.7875 | 0.7835 | **0.7902** | 0.7884 | **0.7931** | 0.7512 | **0.7812** |
| 1 nt del. | 3,651 | 591 | **0.7335** | 0.7248 | 0.6794 | **0.7150** | 0.7020 | **0.7148** | 0.7183 | **0.7235** | 0.6738 | **0.7007** |
| 3 nt del. | 4,782 | 593 | **0.7103** | 0.6984 | 0.6395 | **0.6841** | 0.6560 | **0.6719** | 0.6854 | **0.6936** | 0.6246 | **0.6642** |
| 6 nt del. | 5,794 | 597 | **0.6728** | 0.6567 | 0.6129 | **0.6411** | 0.6057 | **0.6231** | 0.6380 | **0.6509** | 0.5741 | **0.6069** |
| 21 nt del. | 11,642 | 598 | **0.4554** | 0.4265 | **0.3910** | 0.3903 | 0.3126 | **0.3357** | 0.3769 | **0.4065** | 0.2555 | **0.3173** |
| *3′ splice site (acceptor)* | | | | | | | | | | | | |
| SNVs | 38,332 | 598 | 0.7985 | **0.8162** | **0.8163** | 0.8037 | 0.7775 | **0.7968** | 0.7878 | **0.8118** | 0.7328 | **0.7812** |
| 1 nt del. | 8,499 | 597 | 0.7164 | **0.7470** | 0.7299 | **0.7396** | 0.6979 | **0.7131** | 0.7209 | **0.7514** | 0.6053 | **0.6671** |
| 3 nt del. | 9,635 | 598 | 0.7691 | **0.7837** | 0.7715 | **0.7776** | 0.7417 | **0.7594** | 0.7665 | **0.7844** | 0.6931 | **0.7424** |
| 6 nt del. | 10,652 | 597 | 0.7541 | **0.7631** | 0.7422 | **0.7517** | 0.7232 | **0.7399** | 0.7393 | **0.7610** | 0.6980 | **0.7326** |
| 21 nt del. | 17,821 | 598 | 0.6418 | **0.6454** | 0.6122 | **0.6208** | 0.5603 | **0.5883** | 0.6053 | **0.6421** | 0.5286 | **0.5851** |
| *intronic* | | | | | | | | | | | | |
| all SNVs | 114,457 | 599 | 0.4030 | **0.4243** | 0.4115 | **0.4119** | 0.3860 | **0.4094** | 0.3901 | **0.4222** | 0.2973 | **0.3436** |
| 1 nt del. | 26,369 | 598 | 0.2638 | **0.3120** | **0.3054** | 0.3047 | 0.2582 | **0.2786** | 0.2874 | **0.3327** | 0.1354 | **0.1822** |
| 3 nt del. | 25,679 | 598 | 0.3488 | **0.3912** | **0.3897** | 0.3809 | 0.3169 | **0.3438** | 0.3855 | **0.4199** | 0.2031 | **0.2593** |
| 6 nt del. | 23,013 | 597 | 0.4053 | **0.4527** | **0.4579** | 0.4486 | 0.3818 | **0.4061** | 0.4408 | **0.4784** | 0.2792 | **0.3326** |
| 21 nt del. | 12,387 | 598 | 0.5397 | **0.5820** | **0.5839** | 0.5761 | 0.4972 | **0.5354** | 0.5473 | **0.5839** | 0.4348 | **0.4680** |

**Supplementary Table 6** Fine-tuning settings of the five LORIS models, in the order of Supplementary Table 2. Starting weights: SpliceAI, the five published SpliceAI-10k models (one LORIS member each); Pangolin, the 12 published networks (v2), with their eight tissue output layers replaced by one randomly initialized three-class (no site, acceptor, donor) output layer; AlphaGenome, the published all-folds model, of which only the low-rank decoder adapters (LoCon; rank 8, $\alpha = 16$) and a new splice-site head were trained; SpliceBERT, its five SpliceAI-GTEx fine-tunes; SpliceTransformer, the published model. Training: GENCODE lncRNA genes on all chromosomes except the SpliceAI test chromosomes (1, 3, 5, 7 and 9), cross-entropy loss without label smoothing, no gradient clipping. Validation: 1,000 randomly chosen lncRNA genes held out from these chromosomes, evaluated after every epoch; the checkpoint of the best validation epoch was kept. Validation metric, the mean of the donor and acceptor values: top-$K$, the precision among the $K$ top-scoring positions, where $K$ is the number of annotated sites; AP, average precision. One epoch is a full pass over the 143,764 training windows for SpliceAI and Pangolin, and a fresh random sample of the training windows for AlphaGenome (9,000 of 94,927), SpliceBERT (654,284 of 2,207,028) and SpliceTransformer (64,000 of 678,663). Early-stopping patience, in epochs. Effective batch size, training windows per optimizer step. M, million.

| Setting | SpliceAI | Pangolin | AlphaGenome | SpliceBERT | SpliceTransformer |
| --- | --- | --- | --- | --- | --- |
| Fine-tuning strategy | Full | Full<br>+ new head | Decoder adapters<br>+ splice head | Full | Full |
| Trainable parameters | 0.70 M | 0.70 M | 0.96 M<br>(of 451 M) | 19.4 M | 17.1 M |
| Genome build (GENCODE) | GRCh37<br>(v50lift37) | GRCh37<br>(v50lift37) | GRCh38<br>(v50) | GRCh37<br>(v50lift37) | GRCh38<br>(v50) |
| Learning rate | $10^{-4}$ | $10^{-4}$ | $5 \times 10^{-4}$ | $10^{-4}$ | $10^{-4}$ |
| Optimizer | AdamW: $\beta_1 = 0.9$, $\beta_2 = 0.999$, $\epsilon = 10^{-8}$, weight decay $10^{-4}$ | | | | |
| LR scheduler | Cosine annealing to 0 over the maximum epochs, per optimizer step; no warm-up | | | | |
| Effective batch size | 64 | 64 | 16 | 64 | 64 |
| Maximum epochs | 20 | 20 | 15 | 20 | 15 |
| Early-stopping patience | 5 | 5 | 4 | 5 | 4 |
| Validation metric | top-$K$ | top-$K$ | AP | top-$K$ | AP |
| Ensemble members | 5 | 12 | 1 | 5 | 1 |
